# Whole-ecosystem warming shifts dormancy timing but not chill-dependent dormancy dynamics in boreal plants

**DOI:** 10.64898/2026.12.04.771464

**Authors:** Francisco Campos-Arguedas, Erica Kirchhof, Michael G. North, Kyle J. Pearson, Mark P. Guilliams, Paul J. Hanson, Al P. Kovaleski

## Abstract

Warming is expected to advance spring phenology, yet its effects on dormancy remain uncertain in critically affected boreal ecosystems. In a whole-ecosystem warming experiment (up to +9.00 °C), we tracked dormancy shifts over winters in two overstory and two understory species using budbreak and cold hardiness loss (deacclimation) assays. Warming shifted budbreak forcing requirements in opposite directions depending on time: buds from warmer treatments required more forcing to break in fall but less from midwinter onward. Cold hardiness dynamics showed that warming reduced forcing requirements in spring through forcing accumulated in the field, not additional chill. Deacclimation assays provided physiological phenotypes that separate chilling and forcing effects when forecasting phenology and winter risk. The relationships between accumulated chill and dormancy phenotypes were unchanged across the warming gradient and should remain transferable across the warming levels expected for at least the rest of this century.

## Main

Climate change has significant impacts on woody perennial plants through observed shifts in the timing of phenological events, from budbreak and bloom in the spring, and fruiting in summer to leaf senescence in the fall (Keenan *et al*., 2014; Fadón *et al*., 2020; Kovaleski, 2022; Zohner *et al*., 2023). Far less is known about what happens during the dormant season between leaf senescence and budbreak, when physiological shifts are the main phenological changes in plants (Grossman, 2023). Extratropical woody perennials form buds in summer and establish dormancy through fall to protect growing tissues from upcoming low winter temperatures (North & Kovaleski, 2024; Kovaleski, 2024). Low temperature is a fundamental constraint on plant distribution and survival (Burke *et al*., 1976; Körner *et al*., 2016; Körner, 2021), yet winter is the fastest-warming season in some locations (Nichols *et al*., 2022; Lee *et al*., 2023), and the prolonged cold exposure that dormancy requires may be disappearing (Luedeling, 2012; Fernandez *et al*., 2020). Thus, while it is possible warming may reduce constraints related to cold damage, excessive warming may also lead to issues with dormancy completion. With warming already outpacing the adaptive capacity of many tree species (Aitken *et al*., 2008; Anderson *et al*., 2012; Gray & Hamann, 2013; Sáenz-Romero *et al*., 2021), we must understand how warming alters dormancy to forecast where and how woody perennials will persist.

Winter survival depends on effective integration of environmental cues by plants. In particular, two separate temperature responses largely determine the timing of dormancy release and spring growth: chill and forcing. Decreasing daylength and temperature in late summer induce endodormancy, during which growth does not resume in a timely manner even under favorable forcing conditions (i.e., warm temperatures, long daylength) (Lang *et al*., 1987; Anderson *et al*., 2010). During endodormancy, plants accumulate chill, a thermal-time metric of exposure to cold temperatures (e.g., number of days below a threshold temperature such as 10 °C), which is required to release endodormancy and transition into ecodormancy (Luedeling *et al*., 2009a,b). When buds are ecodormant, growth is suppressed only by environmental conditions rather than internal signals, and they can resume growth if exposed to sufficiently warm temperatures for forcing to occur [i.e., as accumulation of growing degree-days (GDDs) occurs; (Arora *et al*., 2003; Cooke *et al*., 2012; Basler & Körner, 2014)]. This results in a well-known negative relationship between chill and forcing: the more chill accumulated, the fewer GDDs are required to resume growth (Luedeling, 2012; Baumgarten *et al*., 2021; Walde *et al*., 2025; Londo & Kovaleski, 2025). Understanding this relationship is particularly important under climate change, as warming alters when and how much chill and forcing accumulate across the dormant season, with consequences for the timing of budbreak in spring (Rossi & Bousquet, 2014; Montgomery *et al*., 2020; Wang *et al*., 2020; Campos-Arguedas *et al*., 2026a).

Cold hardiness is an additional winter survival aspect that changes through this sequence. While typically studied separately, cold hardiness and dormancy processes occur at the same time and have both been shown to be intrinsic components of spring phenology (Londo & Kovaleski, 2017, 2025; Kovaleski *et al*., 2018; Kovaleski, 2022, 2024; North & Kovaleski, 2024). Because buds must lose cold hardiness before they can break, the forcing required for budbreak depends on (i) how much cold hardiness there is to lose and (ii) how fast it is lost – the deacclimation rate (Kovaleski, 2022, 2024; North & Kovaleski, 2024). Cold hardiness – characterized here as the average lowest temperature buds survive – follows a U-shaped pattern through the winter, where it is gained in the fall and lost in the spring in a largely temperature-dependent manner (Campos-Arguedas *et al*., 2026b). Meanwhile, the deacclimation rate for buds increases as chill accumulates through the winter (Kovaleski *et al*., 2018; North *et al*., 2021; Kovaleski, 2022). Dormancy phenotypes based on budbreak alone may therefore confound differences in cold hardiness with differences in chill accumulation that drive the pace of dormancy progression. For example, when fall gains in cold hardiness exceed increases in deacclimation rate, time to budbreak increases (North *et al*., 2024). As changing temperatures act simultaneously on chill, forcing, and cold hardiness, their net effect on physiological changes in plants cannot be inferred from budbreak alone (Kovaleski, 2022, 2024; North & Kovaleski, 2024), making the direction of climatic warming effects on dormancy hard to predict.

Warming can result in contrasting responses in both cold hardiness loss (Kovaleski, 2024) and budbreak phenology (Beil *et al*., 2021), depending on timing. Warmer fall and winter can reduce chill accumulation and delay endodormancy release (Luedeling *et al*., 2009b; Luedeling, 2012). Warmer springs, by contrast, accelerate forcing and cold hardiness loss, advancing budbreak into periods of elevated freeze risk (Campos-Arguedas *et al*., 2026b). Which effect dominates depends on when in the dormant season warming occurs and the temperatures that are experienced. Beyond timing, these risks are unevenly distributed geographically. The boreal forest is among the biomes most susceptible to detrimental effects of warming. In high latitudes and altitudes, growing seasons are short and the margin for phenological error is narrow (Andalo *et al*., 2005; Rossi & Bousquet, 2014; Zohner *et al*., 2020). Warming also acts unevenly across co-occurring life forms in these cold environments. Snow cover holds near-surface temperatures close to 0 °C, and its loss under warming exposes understory plants to both colder midwinter extremes and warm spells (Bokhorst *et al*., 2009; Richardson *et al*., 2013; De Frenne *et al*., 2013; Charra-Vaskou *et al*., 2026). Therefore, temperature-responsive physiological processes, such as dormancy, may progress at different paces in understory and overstory species due to different thermal environments. In addition to their large expanse, these aspects of winter physiology make boreal forests a prime subject for the study of the effects of climatic warming during this time.

Despite its ecological importance and responsiveness to temperature cues, direct dormancy phenotyping remains rarely integrated into warming experiments and global change research of natural ecosystems. Temperature-manipulation studies have extensively documented effects on biomass (Hanson *et al*., 2020), photosynthesis (Dusenge *et al*., 2023), nutrient cycling (Farnsworth *et al*., 1995; Iversen *et al*., 2022) and spring phenology (Wolkovich *et al*., 2012; Richardson *et al*., 2018). Yet they rarely assess how warming restructures the processes that govern dormancy progression (Beil *et al*., 2021) and cold hardiness loss – both of which can contribute to many growing-season responses. Without this mechanistic understanding, observations such as declining phenological sensitivity to warming as temperatures continue to rise (Fu *et al*., 2015; Wolkovich *et al*., 2021) remain difficult to explain, limiting our capacity to forecast plant responses to future climates.

Here we used the Spruce and Peatland Responses Under Changing Environments (SPRUCE) experiment to study climate change effects on dormancy in woody perennial plants. At SPRUCE, a boreal peatland community at the southern edge of the North American boreal forest was exposed to five target levels of continuous whole ecosystem warming (“warming treatments”; +0.00 °C, +2.25 °C, +4.50 °C, +6.75 °C, and +9.00 °C above ambient temperature) and two CO_2_ levels [atmospheric and elevated (+500ppm)] (Hanson *et al*., 2017). Over three dormant seasons (2022-2025), we collected cuttings at semi-regular intervals from four co-occurring species: two overstory conifers (the deciduous *Larix laricina* and the evergreen *Picea mariana*) and two understory evergreen shrubs (*Chamaedaphne calyculata* and *Rhododendron groenlandicum*). We characterized dormancy with two complementary phenotypes (**Fig. 1**). The first is the forcing requirement to reach budbreak, expressed as either time (days) or thermal time (growing degree days; GDDs), which generally decreases with chill accumulation. The second phenotype is the deacclimation rate, the rate of cold hardiness loss under forcing (°C day^-1^). Normalized to each species’ maximum rate, it gives the deacclimation potential (Ψ_deacc_, 0-1, dimensionless), a measure of responsiveness to forcing that increases with chill accumulation. Both phenotypes were measured under the same controlled forcing conditions (22 °C, 16-h day/8-h night). We evaluated whether warming and elevated CO_2_ shifted each of the two dormancy phenotypes in time across the dormant season. Next, we estimated chill accumulation from the temperatures each plant functional group experienced and tested whether chill-phenotype relationships were conserved across warming and CO_2_ levels. We hypothesized that warming would delay dormancy progression in the field by slowing chill accumulation but expected the physiological thermal time relationships that guide field observations to remain unchanged. Finally, we used a cold hardiness framework to predict time to budbreak, where we hypothesized the changes in forcing time required to budbreak would be described by shifts in cold hardiness and deacclimation potential.

**Figure 1.**
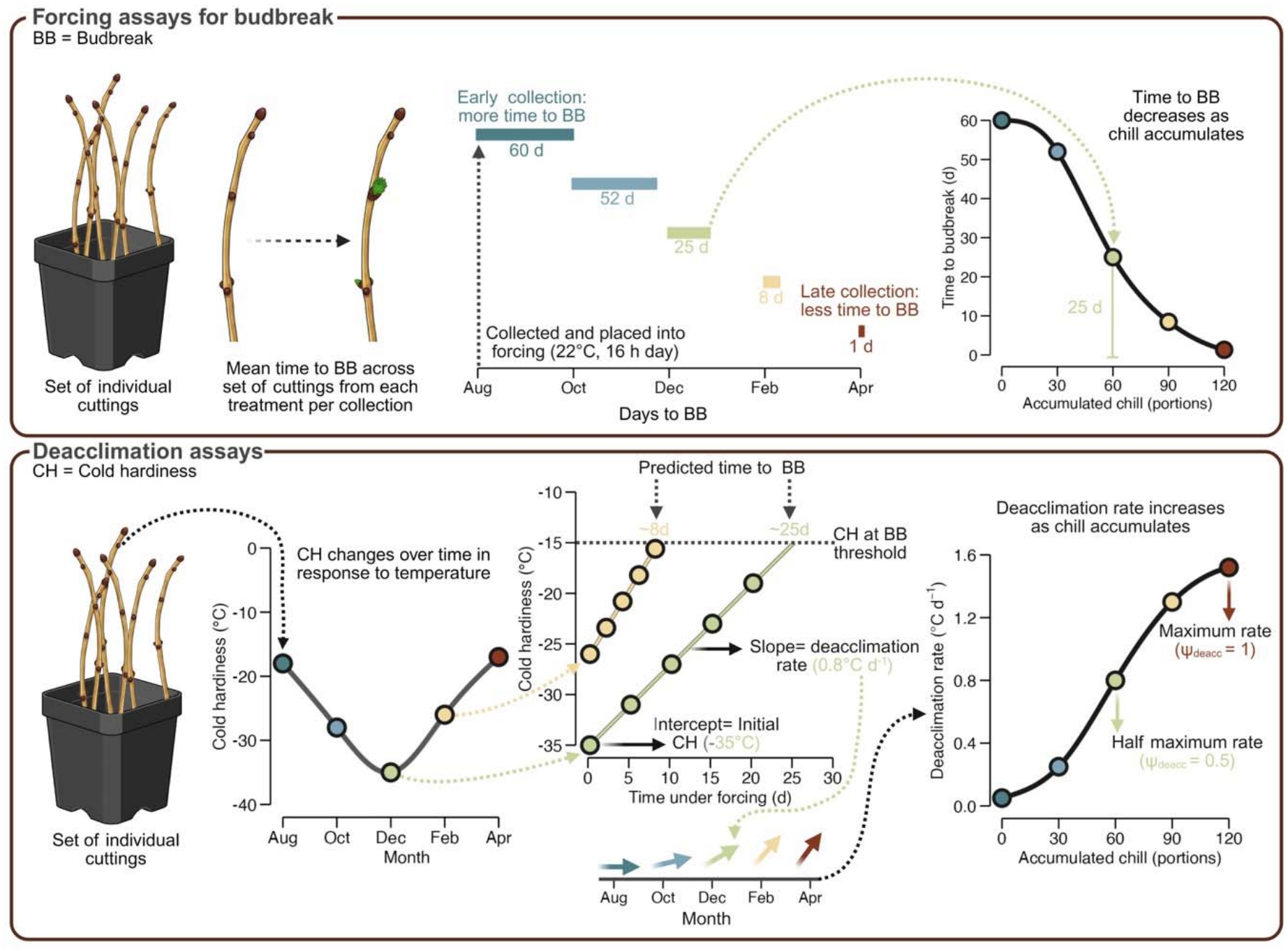
Conceptual overview of two dormancy phenotyping methods. Cuttings collected through the dormant season are placed under forcing (22 °C, 16-h day) to measure either time to budbreak (BB; top panel, forcing assays) or the rate of cold hardiness (CH) loss (deacclimation rate; bottom panel, deacclimation assays). Colors indicate collection date, ranging from early (teal) to late (dark red). This figure was created in BioRender.

## Results

### Warming increases forcing requirement in fall but decreases it in spring

Time under forcing conditions, and consequently growing degree-days (GDDs), required for budbreak (“forcing requirement”) declined over the dormant season for the four species, reflecting the typical progression of dormancy release during winter (**Fig. 2a** for *L. laricina*, all species in **Fig. S1**). The decline was steep from September to December, followed by a shallower decline through spring, with species differences in the rate and magnitude of the decline. *L. laricina* and *R. groenlandicum* declined most sharply until December, whereas *C. calyculata* declined more gradually. *P. mariana* lacked the initial steep phase, with its buds consistently breaking only from about December onward (**Fig. S1, Notes S1**). Warming treatments affected the forcing requirements (**Fig. 2a**), but CO_2_ levels did not (**Notes S2**). We therefore focus here on the effect of warming.

**Figure 2.**
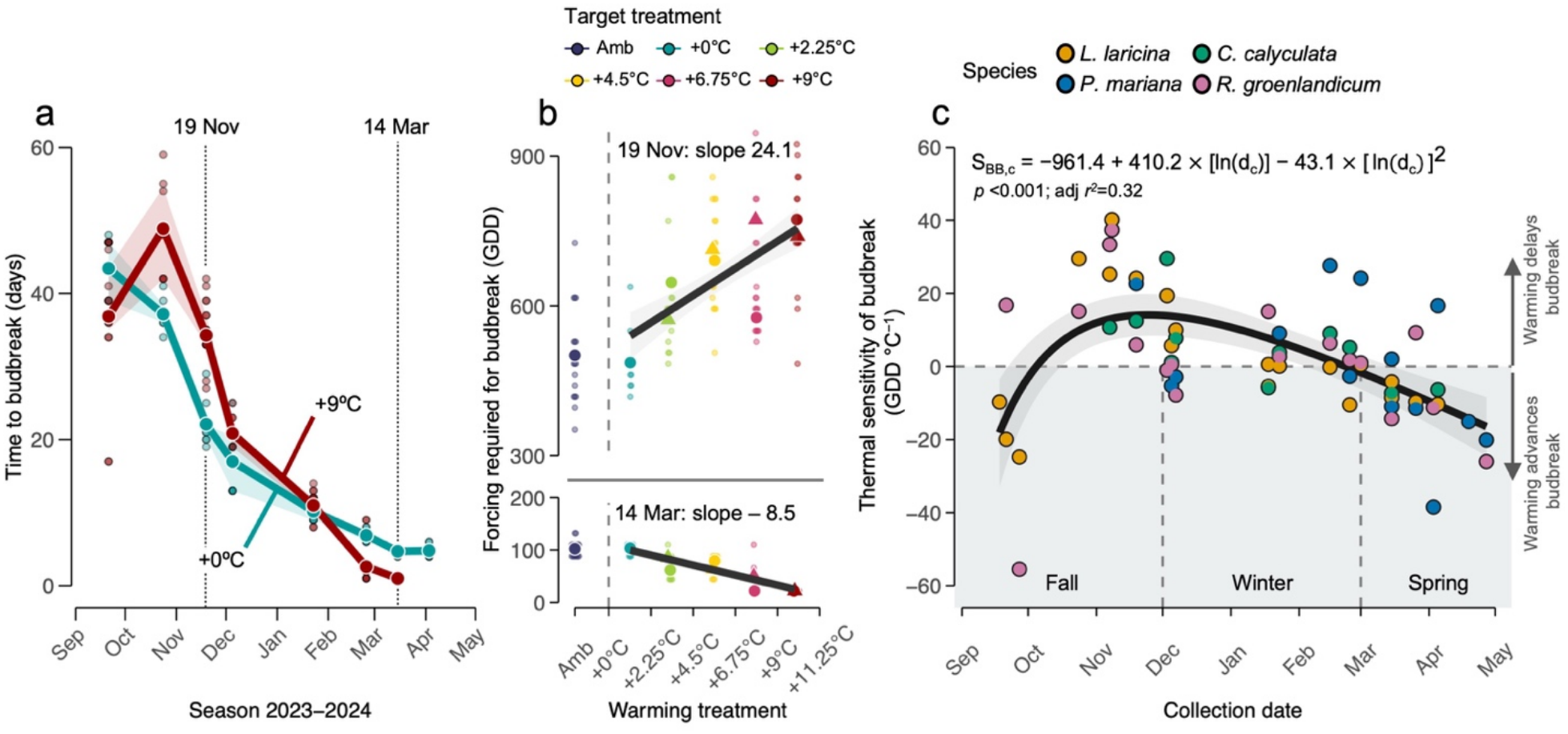
Forcing requirements and thermal sensitivity of budbreak across the dormant season for boreal species under different warming regimes. **(a)** Time to budbreak under forcing conditions (22 °C, 16-h day/8-h night), here shown for *L. laricina* under the unheated control (+0.00 °C) and +9.00 °C treatments during the 2023-2024 season. Time to budbreak for all species, seasons, and treatments are shown in **Fig. S1**. (**b**) Examples of forcing requirements (GDDs; T_base_ = 0 °C) as a function of warming treatment (here *L. laricina* on 19 November 2023 and 14 March 2024) used to determine forcing sensitivity as the slope of linear models. Small points show single bud measurements, while larger points show averages within a treatment. Shapes of larger points represent atmospheric (circles) and elevated CO_2_ (triangles) enclosures, and solid black lines represent linear regression fits. Slopes of required GDDs change per °C of warming for each collection date for all species are shown in **Figs. S2-S5**. **(c)** Thermal sensitivity of forcing requirements for budbreak (*S_BB_*) over time during the dormant season. Solid line represents the negative second-degree polynomial response of *S_BB_* to the natural logarithm of days since 1 August of each season. The log transformation accounts for the faster change in sensitivity early in the season, and the quadratic term allows sensitivity to rise and decline. Meteorological seasons are indicated with dashed vertical lines for reference.

To quantify the direction and magnitude of warming effects on forcing requirements, we calculated the thermal sensitivity of forcing requirements (“forcing sensitivity”) for each collection. We expressed forcing sensitivity as the change in GDDs required to reach budbreak per °C of warming, where positive values indicate increased forcing requirement with warming (e.g., the positive **19 Nov** slope within **Fig. 2b**) and negative values indicate that warming reduced the forcing requirement (e.g., the negative **15 Mar** slope within **Fig. 2b**). Sensitivity was near zero or slightly negative in early fall and increased to a peak near the transition to winter, then declined, becoming negative values in spring (**Fig. 2c**). While absolute forcing requirements were different for each species (**Figs. S2-S5**), the four species shared a common seasonal trajectory in forcing sensitivity to warming (**Fig. 2c, Table S1).**

### Deacclimation rates increase more slowly over the winter under warming

For each collection, we also quantified deacclimation rate – the slope of a linear regression of cold hardiness in response to time under forcing conditions (**Fig. 3a,b, S6-S9**). In all treatments and species, deacclimation rates increased with collection date (**Fig. 3c**). Buds collected in fall and early winter (e.g., collections *i* and *ii* within **Fig. 3a-c**) lost cold hardiness slowly during forcing, whereas late-winter collections (collections *iii* and *iv*) deacclimated faster. Initial cold hardiness, reflected here in the regression intercept, was greater in midwinter (more negative values in collections *ii* and *iii*) and lower in early fall and early spring (collections *i* and *iv;* **Fig. 3a,b**). As with forcing requirements for budbreak, deacclimation rates were affected by warming treatments but not by CO_2_ levels (**Notes S3**).

**Figure 3.**
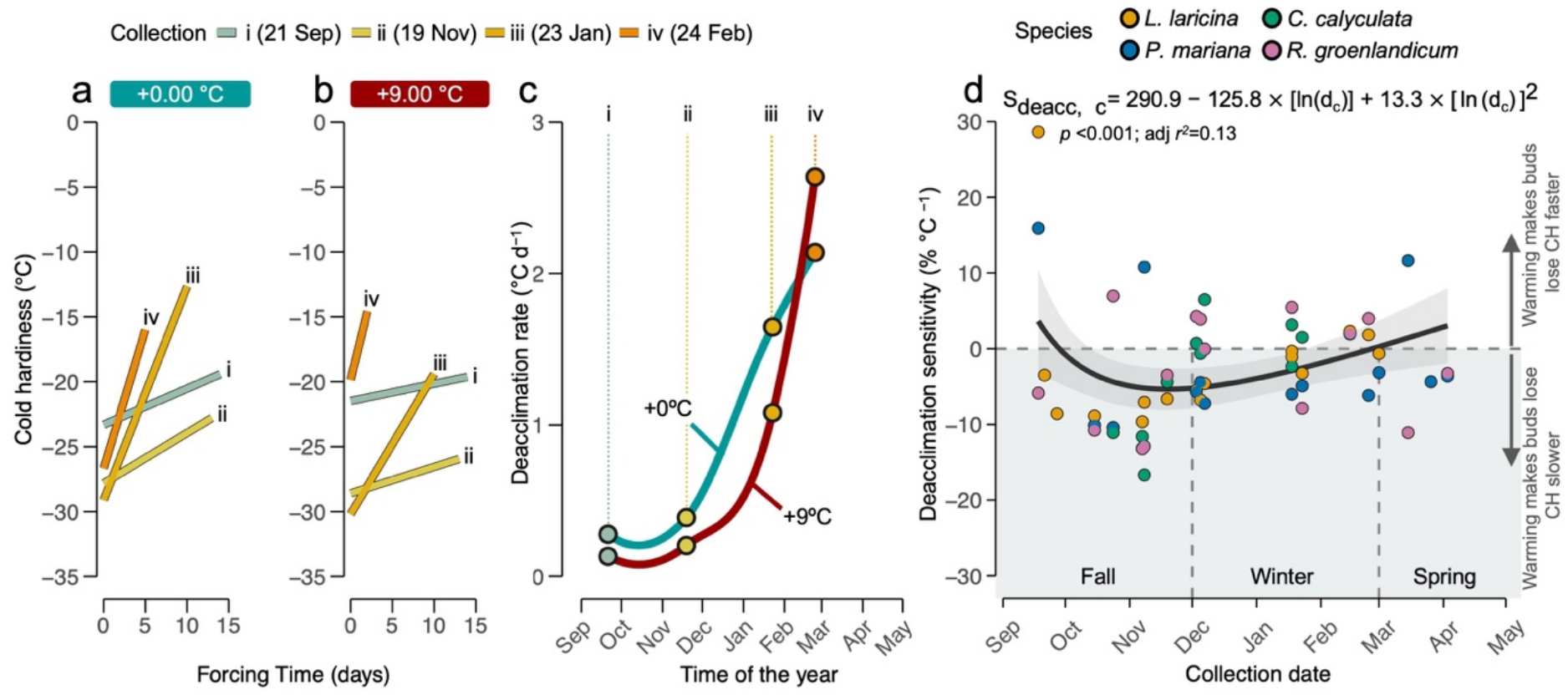
Dynamics of cold hardiness loss across the dormant season for four boreal species under different warming regimes. Sample deacclimation curves showing cold hardiness loss in response to time under forcing conditions (22 °C, 16-h day/8-h night) for *L. laricina* cuttings collected from the (**a**) +0.00 °C and (**b**) +9.00 °C treatments at select times during the 2023-2024 season. Lines are linear regressions of cold hardiness on forcing time for each of four collections (*i*: 21 September 2023; *ii*: 19 November 2023; *iii*: 23 January 2024; *iv*: 24 February 2024). Deacclimation curves for every collection, treatment, species, and season are provided in **Figs. S6–S9**. (**c**) Deacclimation rates (i.e., slope values from **(a, b)** in °C d^-1^) for *L. laricina* across the season for +0.00 °C (teal) and +9.00 °C (red) treatments. Points shown for select collections i-iv. (**d**) Thermal sensitivity of deacclimation rates (*S_deacc_*; in % °C^-1^) over time during the dormant season. Solid black line is the second-degree polynomial response of *S_deacc_* to the natural logarithm of days since 1 August of each season. The log transformation accounts for the faster change in sensitivity early in the season, and the quadratic term allows sensitivity to rise and decline. Meteorological seasons are indicated with dashed vertical lines for reference.

The warming effect on deacclimation rates shifted over the dormant season. For all species, deacclimation rates decreased with warming during fall and early winter (e.g., 0.4 °C d^-1^ vs. 0.2 °C d^-1^ in November for *L. laricina* in +0.00 and +9.00 °C, respectively; **Fig. 3c**). By late winter, this pattern reversed, and warming sometimes increased deacclimation rates (e.g. 2.1 °C d^-1^ vs. 2.6 °C d^-1^ in February for *L. laricina* in +0.00 and +9.00 °C, respectively). In late winter collections, plants exposed to warming had also already lost some of their initial cold hardiness before forcing began (intercepts shown for collection *iv* for *L. laricina* under +0.00 and +9.00 °C treatments were –26 °C and –20 °C; **Fig 3a,b**). We then calculated the thermal sensitivity of deacclimation rates (“deacclimation sensitivity”). For each collection, deacclimation rates were expressed as the percentage change relative to the unheated control’s rate, and deacclimation sensitivity was calculated as the slope of this percentage change against warming (% °C^-1^). Across all four species, deacclimation sensitivity followed the same seasonal trajectory (**Fig. 3d, Table S2**). The effect was increasingly negative during the fall, reaching its minimum in November, meaning that with warming plants would be slower to lose cold hardiness if exposed to spring-like temperatures in the field. Deacclimation sensitivity became positive only from late winter to early spring, though not different from zero. This seasonal pattern approximately mirrors the change in the warming sensitivity of forcing requirements for time to budbreak (**Fig 2d**), demonstrating a connection between the two phenotypes.

### Warming changes chill accumulation patterns

Chill accumulation was different for the understory (∼0.5m height) and overstory (2m) due to different temperatures experienced, but shifts in accumulation caused by warming followed largely similar patterns (**Fig. 4; Notes S4**). Warming delayed the date when temperatures first fell into the chill-effective range (**Fig. 4a**), which resulted in a delay in the start of chill accumulation (**Fig. 4b**). In midwinter, the pattern reversed: temperatures in the cooler treatments often dropped below the range considered effective for chill, and their chill accumulation showed a temporary plateau. Warmer treatments remained within the chill range more often and thus accumulated chill continuously during this period. Responses from fall through midwinter were relatively consistent across years, but spring effects were more variable (**Notes S4**). Generally, temperatures in the warmest treatments rose above the chill-effective range earlier in spring, and chill accumulation ended weeks before it did in the cooler treatments.

**Figure 4.**
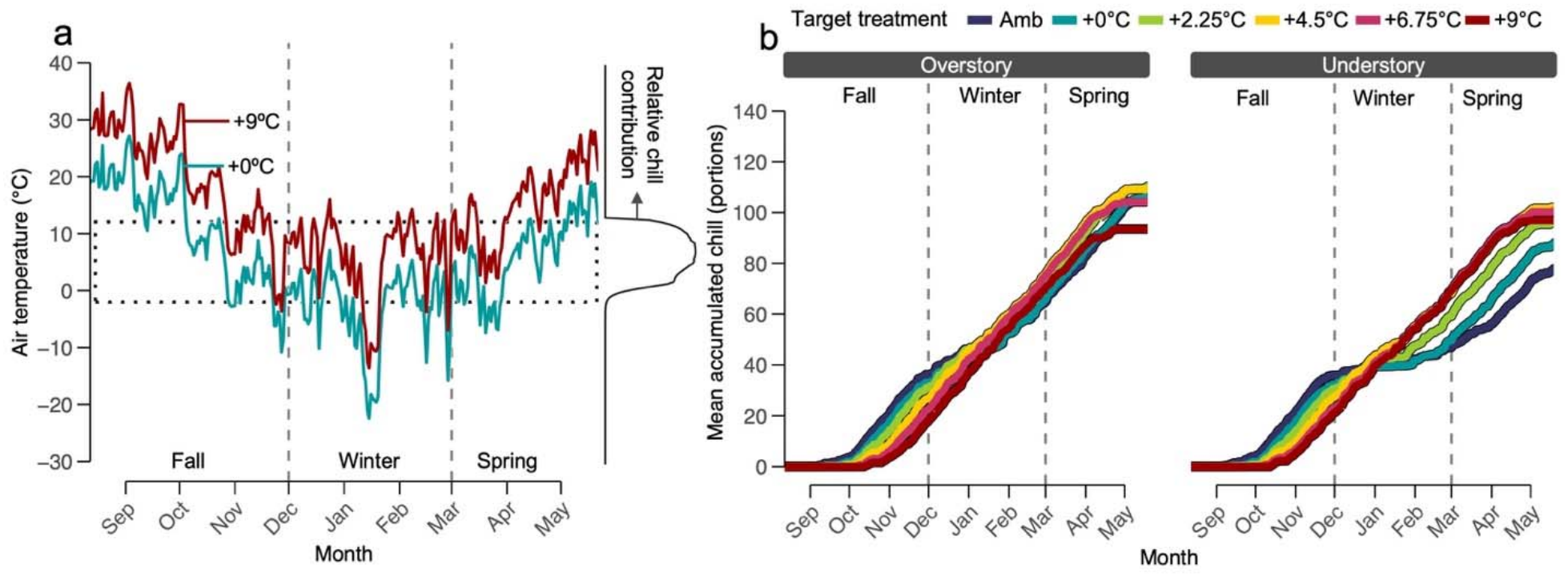
Warming shifted the timing of chill accumulation, with different net effects in the overstory and understory. (**a**) Daily mean air temperature at 2m in the +0.00 °C (teal) and +9.00 °C (red) treatments during the 2023-2024 season. The dotted box represents the chill-effective range, and the curve on the right represents the relative contribution of each temperature to chill portions accumulation for the Dynamic Model (Fishman *et al*., 1987a,b). (**b**) Chill accumulated over time (portions) in each warming treatment for overstory (2m) and understory (∼0.5m), averaged across three seasons (2022-25). Meteorological seasons are indicated with a dashed line for reference. Chill accumulation for individual treatments, seasons, and canopy levels is shown in **Notes S4.**

The balance between the opposing effects of warming on chill accumulation during fall and winter differed slightly by plant functional group. In the overstory, continuous accumulation of chill in midwinter in the warmest treatments was not enough to offset the late start and early end of accumulation, with very similar chill levels starting in midwinter but a marginal decline in total chill accumulated by the end of the season with warming (–1.3 portions per °C of warming, *p* = 0.046). In the understory, the midwinter plateau was much more pronounced due to snow cover, particularly in seasons with deep snow accumulation (**Notes S4**). As a result, understory total chill accumulated by the end of the season tended to increase with warming (+1.5 portions per °C of warming, *p* = 0.069).

## Warming shifts dormancy timing, but thermal time relationships are not affected

Because warming altered chill accumulation, we tested whether the relationships between each dormancy phenotype and the accumulated chill were changed by warming. In all four species, forcing requirement declined exponentially with accumulated chill (**Fig. 5a**), but the decline was not affected by warming treatments (**Table S3**). Forcing requirement in responses to accumulated chill fell most steeply for *L. laricina* and *C. calyculata*, least steeply for *P. mariana*, and at an intermediate rate for *R. groenlandicum*.

**Figure 5.**
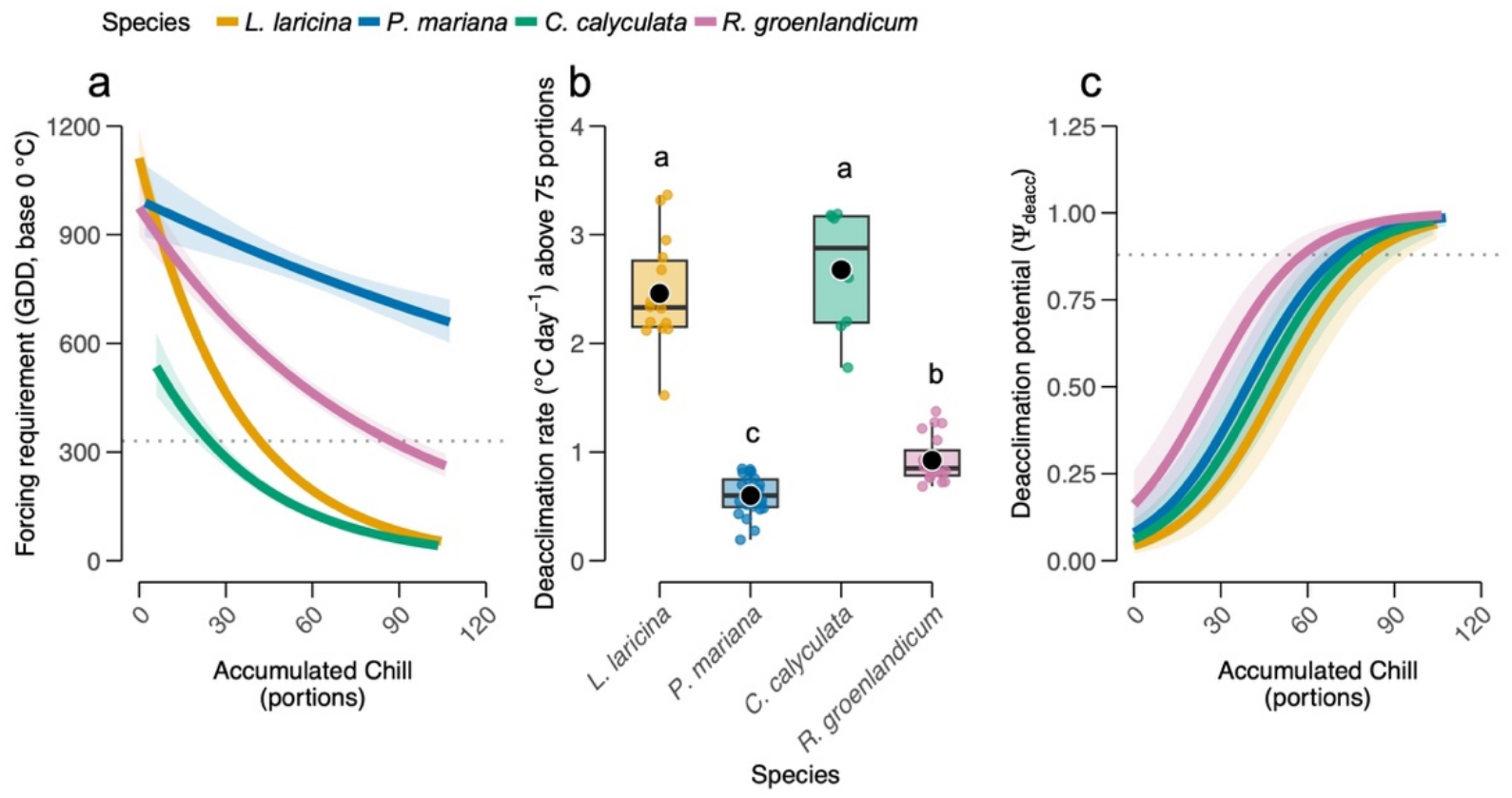
Responses of dormancy phenotypes to chill accumulation for four boreal species. (**a**) Species-specific relationship between chill accumulation and forcing required to budbreak (GDDs calculated using T_base_ = 0 °C). Line represents species-specific exponential decay models. Model estimates and fit details are shown for each species in **Fig. S11**. (**b**) Maximum deacclimation rates for each species, measured above 75 chill portions. Small points indicate individual measurements; large black point shows species average. Different letters indicate significant differences among species (Tukey’s HSD, *p* ≤ 0.05). (**c**) Species-specific binomial model of deacclimation potential as a function of chill accumulation. Species-specific parameter estimates for deacclimation potential in **Table S5**.

Deacclimation rates increased nonlinearly with chill accumulation in all four species (**Fig. S10**). Here we defined each species’ maximum deacclimation rate as the average of rates measured above 75 chill portions. Maximum rates were highest in *L. laricina* and *C. calyculata*, and roughly three- to four-fold lower in *P. mariana* and *R. groenlandicum* (**Fig. 5b**). To compare the response to chill across species despite these differences, we used deacclimation potential (Ψ_deacc_), the observed deacclimation rate at any time divided by the species’ maximum deacclimation rate. Deacclimation potential increased logistically with accumulated chill in all four species (**Fig. 5c**), and with similar curves among species, despite contrasting growth forms (evergreen vs. deciduous within overstory species) and different chill environments (overstory vs. understory). As with forcing requirements of budbreak, warming treatments did not affect the relationship between deacclimation potential and chill accumulation (**Table S4**).

Although thermal time relationships for both phenotypes remained true within the range of warming here, the two dormancy phenotypes resulted in very different estimates of chill requirements for overcoming dormancy for each species. Using the forcing requirement curves, we defined the chill requirement as the accumulated chill at which predicted forcing requirement fell to 330 GDDs (15 d under the forcing conditions used here; horizontal dotted line in **Fig. 5a**). Chill requirements were lowest in *C. calyculata* (24 portions) and *L. laricina* (42 portions) and higher for *R. groenlandicum* (87 portions). *P. mariana* has the apparent highest chill requirement (>120 portions), as it never reached the 330 GDDs forcing threshold by the last collection dates in spring. Using deacclimation potential, we defined the chill requirement as the accumulated chill at which Ψ_deacc_ reached 0.88 (i.e., 88% ecodormant; horizontal dotted line in **Fig. 5c**), a threshold near maximal responsiveness to forcing. This threshold was reached at 58 chill portions for *R. groenlandicum*, 71 portions for *P. mariana*, 75 portions for *C. calyculata* and 82 portions for *L. laricina.* Estimated chill requirements therefore spanned over 100 chill portions range when dormancy was assessed through budbreak forcing requirements (24 to >120 portions), with *P. mariana* never reaching the 330 GDDs threshold, but only a 24 portions range when assessed through deacclimation potential (58 to 82 portions).

## Cold hardiness dynamics explain budbreak timing

Considering the mirrored sensitivity responses to warming for both forcing and deacclimation rates (**Figs. 2c** and **3d**), and that forcing requirements for each species had a similar but inverse distribution to deacclimation rates (e.g. *P. mariana* shows the highest forcing requirements in **Fig. 5a** and lowest maximum deacclimation rate in **Fig. 5b**), we tested whether the two responses are connected using the following relationship [adapted from Kovaleski (2022)]:

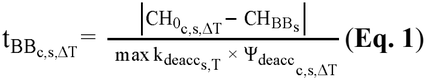

where t_BBc,s,ΔT_ is the average time to budbreak under forcing conditions for cuttings of species s, collected at time c under warming treatment ΔT. In this relationship, t_BBc,s,ΔT_ is equal to the difference between the initial cold hardiness of the buds at time *c*,species *s* and warming treatment ΔT (CH_0c,s,ΔT_) and the species-specific value of cold hardiness at budbreak (CH_BBs_) divided by the species-specific maximum deacclimation rate at the forcing temperature T (max k_deaccs,T_; here T = 22 °C) modulated by the chill-response of deacclimation potential at collection time *c*, species *s* and warming treatment ΔT (Ψ_deaccc,s,ΔT_). For this comparison, we used the observed time to budbreak from our forcing experiments (e.g., values for each warming treatment in each date within **Fig. 2a**), and a predicted time to budbreak following **Eq. 1** using observed values of CH_0c,s,Δ*T*_ and estimated Ψ_deaccc,s_ based on chill accumulation at each collection time *c* (following curves in **Fig. 5c**), while the other two variables are species-specific constants (**Table S6**).

We found a strong relationship between observed time to budbreak and the predicted time to budbreak using a cold hardiness framework across all four species and collections (**Fig. 6a**; *r*^2^ = 0.82, RMSE = 6.7d, bias = –1.4d). Predictions were strongest for *L. laricina* and *C. calyculata*, where the percentage of cuttings reaching budbreak was high at most collections (**Notes S1**). Errors were largest for *R. groenlandicum* and *P. mariana* – the two species with slower deacclimation rates (**Fig. 5b**) and with lower percent budbreak at most collections (**Notes S1**). Error in predicted time to budbreak also tended to be greater at low deacclimation potential levels (i.e., low chill accumulation; lighter points within **Fig. 6**; **Fig. S12, Table S7**).

**Figure 6.**
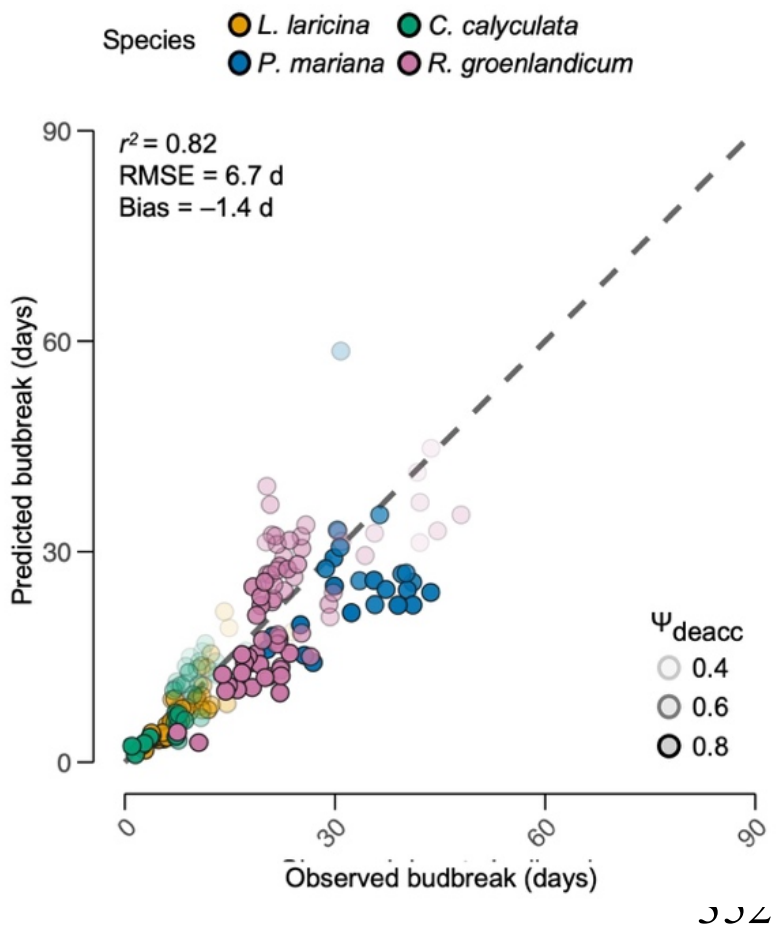
Comparison of budbreak observations with predictions from the cold hardiness framework. Budbreak observations are the average time to budbreak for cuttings within forcing chambers for individual assays. Predictions use the cold hardiness framework specified within **Eq. 1**. Dashed line shows 1:1 relationship between observations and predictions. Data here includes collections where Ψ_deacc_ ≥ 0.25. Complete dataset is shown in **Fig. S12.**

## Discussion

Climate warming is affecting phenology and adaptation within species’ current distributions by acting on the physiological plasticity of plant responses to rapidly changing abiotic conditions (Ettinger *et al*., 2020; Hernández-Carrasco *et al*., 2026). At SPRUCE, warming shifted dormancy progression of boreal forest plants, and the direction of its effect on forcing requirement reversed over the dormant season: warming increased the time under forcing required for budbreak in fall, but decreased it after midwinter. Deacclimation potential followed a similar pattern, with warming delaying its seasonal increase. These results add to the growing body of evidence that the phenological effects of warming depend on when in the annual cycle warming occurs (Beil *et al*., 2021; Giambuzzi & Richardson, 2024). Although responses changed in time, the physiological thermal time relationships between accumulated chill and dormancy phenotypes (forcing requirement and deacclimation potential) were conserved across the 9 °C warming gradient and were unaffected by elevated CO_2_ in our experiment.

Integrating cold hardiness and dormancy in a single framework (**Eq. 1**) produced good predictions of time to budbreak across all four species and collections [e.g., comparable and lower RMSE/P to those within Basler (2016)]. This extends previous work linking cold hardiness, deacclimation and budbreak (Kovaleski, 2022; North & Kovaleski, 2024; Campos-Arguedas *et al*., 2026a) to a new set of species under both warming and elevated CO_2_ using data for budbreak under forcing conditions. Within this framework, deacclimation potential increases over the dormant season in response to chill accumulation and modulates the rate at which cold hardiness is lost, resulting in the effective, measured rate. By late winter, deacclimation potential was close to its maximum (**Fig. 5c**) and field temperatures in the warmer plots were already promoting cold hardiness loss. Although field forcing cannot be measured directly, in our data it is reflected in the lesser initial cold hardiness late in the season, especially in the warmest treatments [e.g., −20 °C at +9.00 °C vs. −26 °C in +0.00 °C for *L. laricina* in late February; **Fig. 3a,b**; Campos-Arguedas et al. (2026b)]. Because less cold hardiness must be lost before budbreak can occur, less cold hardy buds reach budbreak sooner under forcing (Kovaleski, 2022; North & Kovaleski, 2024; Mura *et al*., 2025). Thus, the shorter time to budbreak in spring observed under warming in our study was mainly a consequence of buds having already lost cold hardiness in the field, a variable that can be measured directly. We speculate that the same mechanism underlies warming-driven advances in budbreak reported in other studies (Ladwig *et al*., 2019; Malyshev, 2020; Beil *et al*., 2021).

Our sensitivity analyses for forcing requirement to budbreak and for deacclimation rates provide further evidence of the connection between cold hardiness dynamics and the budbreak phenotype. The seasonal trajectories of both sensitivities in time mirrored each other (**Fig. 2c**; **Fig. 3d**). With warming, budbreak was slower in fall and early winter, but faster by spring, showing a very similar response to shorter term warming across winters in other species (Beil *et al*., 2021). The point at which the forcing sensitivity of budbreak crossed zero (∼March) coincides with the time when chill accumulation reached the chill requirement estimated from deacclimation potential. By mid- to late winter, all treatments had chill accumulated resulting in high levels of deacclimation potential, which is reflected in deacclimation sensitivity not being different from zero starting in mid-winter. Thus, the negative forcing sensitivity observed in spring is most likely a result of reduced initial cold hardiness of buds in warmer treatments, and not faster advancement of dormancy.

Chill models have long been used to describe the thermal time required for dormancy progression, with some proving more robust estimations than others (Luedeling *et al*., 2009b; Wang *et al*., 2020; Fernandez *et al*., 2020; Baumgarten *et al*., 2021). Here we used the Dynamic Model for its better transferability across environments (Zhang & Taylor, 2011; Luedeling, 2012), despite known issues with its neglecting of contributions from below zero temperatures based on experimental results (Baumgarten *et al*., 2021, 2023; North *et al*., 2024; Nanninga *et al*., 2026). Chill accumulation shows a reversal in midwinter, where warmer treatments continue to accumulate chill while colder treatments fall below the accumulation range (**Fig. 4**). This type of reversal may be a result of the chill models being developed based on budbreak data, where we observe the negative sensitivity starting at that time. Therefore, as this negative sensitivity is a result of decreased initial cold hardiness (i.e., accumulated forcing), deacclimation potential could represent a more robust dormancy phenotype for chill model evaluation until dormancy mechanisms are uncovered (Ding *et al*., 2024). Although suggested as not varying across species, the inflection point of deacclimation curves has differed among studies (Kovaleski *et al*., 2018; Kovaleski, 2022; North *et al*., 2022; Londo & Kovaleski, 2025). This variation suggests that deacclimation phenotyping, current chill models, or both still need refinement.

Here we show buds are approximately fully ecodormant at a similar time for all species based on deacclimation potential, at an average of 72 portions (**Table S5**). These results explain why forcing-only phenology models (i.e., based only on GDDs accumulation) can be robust for many temperate and boreal species [e.g. Linkosalo et al. (2006, 2009, 2010); Vitasse et al. (2011); Pauling et al. (2014); Olsson & Jönsson (2014); Cai et al. (2014); Basler (2016); Walde et al. (2025) and Rauschkolb et al. (2026)]. Most of the phenology records used in these studies are from locations in North America and Europe (Parmesan, 2006) where chill accumulation at present and in the near future typically meets or exceeds the ∼72 portions requirement (Luedeling *et al*., 2011). Chill fulfillment has previously been speculated as the explanation for the success of forcing-only models (Linkosalo *et al*., 2006; Vitasse *et al*., 2011), but this contradicts classic budbreak-based dormancy requirements, which vary widely among species and can exceed 72 chill portions [24 to >120 portions here; 39 to 94 portions among grapevine cultivars in Londo & Kovaleski (2025)]. Consistent with the similar progress of dormancy in deacclimation potential observed here (**Fig. 5c**), a cold hardiness model using a single deacclimation potential curve for three grapevine (*Vitis spp.*) cultivars predicted budbreak across eight locations with a large range of winter climates (Campos-Arguedas *et al*., 2026a) despite the reportedly different chill requirements for each cultivar based on budbreak (Londo & Johnson, 2014; Londo & Kovaleski, 2025). Additional support to the similar advance in dormancy across species is the lack of a species effect in budbreak sensitivity to warming both in our continuous warming experiment and elsewhere in short term warming (Beil *et al*., 2021), despite differences in absolute forcing requirements, and largely overlapping ranges for the four species (**Fig. S13**). Therefore, further phenotyping of cold hardiness dynamics across geographical regions could help confirm our observations of warmer climate effects on dormancy and budbreak, study the effects of other variables such as daylength, and identify whether variations in cold hardiness influence the observed timing of spring phenology across climatic gradients.

Our framework for budbreak, combined with the notion that buds approach full ecodormancy in many temperate environments, provides an explanation for declining sensitivity of spring phenology to warming that is different from chilling as previously suggested (Fu *et al*., 2015). Others have proposed that non-linear relationships between temperature and phenology could explain the pattern (Ettinger *et al*., 2020; Wolkovich *et al*., 2021). Here, the deacclimation caused by spring temperatures is inversely proportional to time to budbreak (within the denominator of **Eq. 1**), and rates of deacclimation increase with temperature. Therefore, additional warming can result in progressively smaller reductions in time to budbreak without requiring decreases in chill accumulation (or the deacclimation potential response to chill).

Our experimental design revealed snow-driven microclimate effects within the boreal community that depended on plant stature affecting dormancy progress. In the colder plots, the understory accumulated less chill than the overstory, largely due to a midwinter plateau under snow cover, whereas in the warmer plots both groups reached similar end-of-season totals (**Fig. 4b**). Because understory species overwinter mostly beneath snow, which buffers them from air temperature extremes (Petty *et al*., 2015; Campos-Arguedas *et al*., 2026b), the accounting of such microclimate differences may be important in dormancy studies that estimate chill accumulation from temperature-based models. Paradoxically, this effect may become less relevant as loss of snow cover makes understory temperature conditions converge with those of the overstory (Marty *et al*., 2017; Mohammadzadeh Khani *et al*., 2022; Burakowski *et al*., 2022), a shift that may not only affect understory woody perennials such as those studied here but also extend to herbaceous plants (Pauling *et al*., 2014; Zettlemoyer & Lesica, 2026). Snow affects not only how much chill buds accumulate, but how it is accumulated. By buffering buds from air temperature, snow also attenuates temperature fluctuations, which enhance chill accumulation in some models (Fishman *et al*., 1987b,a; North *et al*., 2024). Changes in snow depth may therefore alter chill accumulation beyond what mean temperatures alone would predict. In addition, earlier snowmelt exposes buds to air temperatures earlier in spring, advancing the accumulation of GDDs in time. As a result, understory species in boreal and cold temperate environments with high snowfall may show the most complex responses to climate change and the largest shifts in dormancy.

Elevated CO_2_ did not affect forcing requirements or deacclimation potential responses at SPRUCE, consistent with the absence of CO_2_ effects on cold hardiness in these species (Campos-Arguedas *et al*., 2026b). Carbohydrates have been linked to both cold hardiness (Morin *et al*., 2007) and dormancy (Bonhomme *et al*., 2005; Tixier *et al*., 2019; Jahed & Sherif, 2025), but CO_2_ enrichment does not necessarily increase nonstructural carbohydrate concentrations in tissues, even when growth increases (Tognetti & Johnson D., 1999; Bigras & Bertrand, 2006). Instead, temperature treatments were the driver of differences observed, acting through both chill and forcing accumulation. Because the relationships between accumulated chill and dormancy phenotypes were unchanged across treatments, the observed seasonal reversals in sensitivity do not reflect changes in the underlying physiology with warming or CO_2_. This suggests that current atmospheric CO_2_ levels already result in maximized phenotypic responses, and that temperature-based phenology models should remain applicable under future conditions, without needing to account for direct effects of elevated CO_2_.

Our results show that a warming climate alters bud dormancy progression by shifting the timing of chill accumulation, while the relationships between accumulated chill and dormancy phenotypes remain robust across the 0 to +9 °C warming treatments and under elevated CO_2_ in our experiment. The range of our treatments spans and exceeds the warming projected through 2100 even under the very high emissions scenario (SSP5-8.5) with the +6.75 and +9.00 °C treatments providing a margin for the greater warming projected over land (Lee *et al*., 2023). Therefore, models built on experimentally determined chill-phenotype relationships should remain transferable across the warming levels expected for at least the rest of this century, and likely beyond. The temporal shifts in dormancy observed will have opposite consequences across the dormant season. In fall and early winter, warming will delay chill accumulation and, with it, dormancy progression. This will keep forcing requirements high and deacclimation slow, such that early warm spells will unlikely trigger cold hardiness loss or budbreak. After midwinter, this protection disappears: warming will then lower the forcing requirement when deacclimation potential is maximized, increasing the potential for early cold hardiness loss and budbreak, both associated with greater freeze risk (Vitasse *et al*., 2014; Campos-Arguedas *et al*., 2026a). Therefore, dormancy shifts will only affect the potential for cold damage due to midwinter deacclimation, but decrease in chill accumulation with warming will not affect timing of budbreak in field conditions in high chill accumulation environments. Because warming alters chill and forcing differently on the boreal forest floor and the canopy, it may also reorganize the phenological sequence of understory and overstory species rather than advance them synchronously. Importantly, we have shown that deacclimation potential provides a physiological explanation for the success of forcing-only models in predicting spring phenology in chill-rich environments. However, more complex models, such as the cold hardiness framework presented here, are needed to better understand plant adaptation to current and future climates, and particularly for the study of underlying genetic and physiological mechanisms of adaptation.

## Materials and methods

### Study site and treatments

Plant material was collected from trees and shrubs within the Spruce and Peatland Responses Under Changing Environments (SPRUCE) experiment. SPRUCE is located at the Marcell Experimental Forest in Minnesota, USA, at the S1-Bog, in the southern edge of the boreal zone (47° 30.476′ N; 93° 27.162′ W). The S1-Bog is an ombrotrophic peatland with large and rapid diurnal and seasonal temperature fluctuations (subhumid continental climate) (Verry *et al*., 1988). Climate conditions were manipulated within ten large open-top enclosures (12.8m diameter, 7m height) built surrounding plants in 2015. Each enclosure was constructed with double-walled transparent greenhouse panels to allow increase in air and soil temperature, and in CO_2_ concentration. Additionally, a subsurface corral provides hydrologic isolation, allowing the soil to be warmed to match levels of air temperature warming (Hanson *et al*., 2017). Canopy vegetation (overstory) is dominated by the tree species *Picea mariana* (Mill.) B.S.P (black spruce) and *Larix laricina* (Du Roi) K. Koch (larch). The understory includes ericaceous shrubs, from which two species were included in collections: *Rhododendron groenlandicum* (Oeder) Kron & Judd (Labrador tea), and *Chamaedaphne calyculata* (L.) Moench. (leatherleaf) (Hanson *et al*., 2017)

Five levels of ecosystem warming were applied, with target temperature treatment increases of: +0.00 °C, +2.25 °C, +4.50 °C, +6.75 °C, and +9.00 °C above ambient. Two enclosures were assigned to each warming level, with one enclosure per level also receiving elevated CO_2_ (∼500 ppm above ambient). The SPRUCE project operated year-round with deep-soil heating initiated in June 2014, air warming beginning in August 2015 (Hanson *et al*., 2016) and CO_2_ fumigation during the growing season starting in June 2016 (Hanson *et al*., 2021), with treatments ending in December 2025. The enclosures were constantly heated using propane-fired heat exchangers and a system of air blowers and conduits. A detailed description of the experimental setup and treatments is provided within Hanson et al. (2017). Ambient temperature was monitored in two adjacent non-enclosed plots, here referred to as “Ambient” or “Amb”. Temperature was recorded at 30-min intervals across each plot. For the overstory species, we used air temperature measured at 2m height. For the understory shrubs, we used air temperature at 0.5m (the height closest to the shrub canopy), replaced by soil surface temperature (0m) whenever snow was present, to better reflect the temperatures experienced by shrubs bent under the weight of snow. Snow presence was determined from PhenoCam images as a binary variable (present/absent; Richardson et al. (2025)].

### Temperature characterization and chill accumulation

To characterize the effective temperature treatments within each plot, we computed the average relative temperature adjustment for each plot in relation to ambient temperature plots (effective ΔT). Rather than using a global average per plot, for each collection date *c*, the cumulative mean temperature for each plot *p* (T̄ _p,c_) was calculated as the mean of all daily temperatures from 1 August of through each collection date *c* within a season:

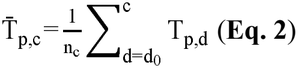

where *d_0_* is 1 August and *n_c_* is the number of days from *d_0_* to collection date *c*. The reference temperature for each collection was defined as the mean of *T̄_p,c_* across the two ambient reference plots (both non-warmed and without enclosure). The effective temperature differential between any plot and ambient plot temperatures (ΔT) was then calculated as:

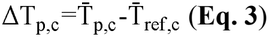

where T̄ _ref,c_ is the cumulative mean temperature of the reference plots for each collection within a season. Thus, ΔT represents the cumulative warming each plot had experienced relative to ambient conditions up to each collection date. We used ΔT as the warming level when calculating thermal sensitivity.

Hourly temperatures for each treatment were used to calculate chill accumulation with the Dynamic Model (Fishman *et al*., 1987b,a) in the *chillR* package (Luedeling *et al*., 2023). Chill accumulation calculations began on 1 July of each year and used the temperatures records described above for each canopy position (2m for overstory; 0.5m/0m for understory; **Notes S4**). To test whether warming altered total seasonal chill, end-of-season chill accumulation was related to target warming, canopy position, and their interaction with a linear mixed model including season as a random intercept [lme4; Bates et al. (2015)]. Warming effects within each canopy position were estimated with linear models including season as a fixed effect (**Notes S4**).

### Budbreak assays

From August through May of each season, cuttings from the four species were collected at semi-regular intervals for budbreak forcing and deacclimation assays. Cuttings were placed in plastic bags with moist tissue paper, transported in a cooler with ice and water mix (∼0 °C) and stored overnight at 4 °C. To minimize destructive sampling within the plots, bud samples were pooled from multiple individuals of the same species within each enclosure. For each bud forcing assay, 10 cuttings per treatment per species were placed in square 8cm pots arranged in plastic seedling trays filled with deionized water, then placed under constant forcing conditions (22 °C, 16-h day/8-h night photoperiod) in a walk-in growth chamber.

Buds were evaluated periodically, and budbreak was recorded for individual cuttings when it occurred in any of its buds (when multiple buds present in individual cuttings). Time to budbreak (t_BB_) was the number of days between the date of collection and the date when budbreak occurred for each cutting. The percentage of buds that broke was calculated as a measure of budbreak completeness (**Notes S1**).

We generally followed USA-NPN phenophase definitions (Denny *et al*., 2014; Denny & Crimmins, 2023) and scored the earliest phenological stage identifiable for each species’ bud type, acknowledging differing bud and flower morphologies among species. For the overstory species (*L. laricina*, *P. mariana*), budbreak was scored on vegetative buds, once a green needle tip was visible at the end of the bud but prior to needle elongation. For the understory species, overwintering terminal floral buds were evaluated and budbreak was scored according to each species’ floral structure. In *R. groenlandicum*, whose flowers form a corymbose raceme protected by bud scales, budbreak was recorded when one or more floral tips became visible from under the scales. In *C. calyculata*, flowers are small bells along the apical region of a leafy terminal raceme and overwinter as individual floral buds. In this species, budbreak was recorded when at least one flower reached the balloon stage, with petals expanded and the distal end of the flower open, exposing the reproductive whorls.

### Deacclimation assays

Bud cold hardiness was measured using differential thermal analysis (DTA) as described by Mills et al. (2006). Briefly, buds were excised from the twigs and shoots avoiding damage to their internal structure and placed on thermoelectric modules (TEMs). Samples were then exposed to decreasing temperature in an environmental chamber. The temperature program held temperature at –5 °C for 5 hours, followed by a decrease to –55 °C at a rate of –6 °C h^−1^, and a final hold at –55 °C for 2 hours. Low temperature exotherms (LTEs) representing intracellular ice formation and bud death were recorded as voltage signals using a Keithley 6510 multimeter data acquisition system (Keithley Instruments), with LTE signals referenced to temperatures recorded by a thermocouple (22 AWG).

For deacclimation assays, additional cuttings were kept under the same forcing conditions, and cold hardiness was measured repeatedly during forcing, starting with field cold hardiness on the day of collection (day 0). Intervals between measurements were longer early in the dormant season (e.g., every ∼5 days) decreasing to daily measurements as chill accumulation progressed and deacclimation rates increased. For each species × collection × treatment combination, the effective deacclimation rate [*k_deacc_*; °C of cold hardiness lost per day (Kovaleski, 2022)] was the slope of a linear regression of LTE (°C) on time under forcing (days). A full model was fit for deacclimation rate (*k_deacc_*) using CO_2_ concentration, plot temperature, and collection as explanatory variables. Rates were estimated only for combinations with at least three distinct forcing time points, and negative rates were set to zero. Initial cold hardiness (CH_0_) was the mean LTE on day 0 of forcing.

### Data analysis and statistical tests

All data were analyzed using R [ver. 4.4.0; (R Core Team, 2024)] within R Studio (Posit team, 2024), using three dormant seasons (2022-23, 2023-24, and 2024-25). Given the regression-based experimental design, warming was treated as a continuous variable, represented by ΔT_p,c_ (the cumulative mean temperature for each plot; **Eq. 2**). Ambient (non-enclosed) plots were excluded from all model fitting, because factors other than temperature differ between enclosed and non-enclosed plots, but they are shown in figures for reference. Relationships between phenotypes measured here and warming and CO_2_ were modeled through multiple linear regression. Terms in linear models were tested with Type II ANOVA. Nested models were compared with F-tests (linear models) or likelihood-ratio tests (generalized linear models), together with AICc [MuMIn package; Bartoń (2026)]. The simpler model was retained unless the more complex one significantly improved fit. Significance was assessed at α = 0.05.

The effects of elevated CO_2_ on time to budbreak and on deacclimation rate were tested separately for each species with linear models including warming, CO_2_, collection, and all their interactions. Because CO_2_ had no significant main effect or interaction in any species (**Notes S2, S3**), it was excluded from all subsequent analyses.

### Thermal sensitivity of forcing requirements for budbreak

Thermal sensitivity of forcing requirements for budbreak (“forcing sensitivity”; *S_BB_*) was defined as the change in GDDs required to reach budbreak per °C of warming. Forcing requirement, in growing degree-days (GDDs) was calculated as the t_BB_ multiplied by the forcing temperature (22 °C) minus the base temperature (T_base_ = 0 °C). For each species and collection, it was estimated as the slope β_1,c_ of the linear response:

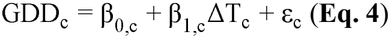

where GDD_c_ is the forcing required to reach budbreak for collection c, β_0,c_ is the intercept (forcing required to reach budbreak at ΔT_c_ = 0°C), β_1,c_ is the slope representing sensitivity of forcing requirement to changes in temperature (the change in GDDs per °C of warming), and ε_c_ is the residual error. Slopes were estimated separately for each collection to capture variation in warming sensitivity, and only for collections with at least four unique target temperature levels and at least 15 individual budbreak observations to ensure stable parameter estimates.

To describe how forcing sensitivity changed through the dormant season, the collection-level sensitivities *S_BB_* of all species we used a second-degree polynomial function of log-transformed collection date. Since observations belonged to four different species, we fitted first a full interaction model to test potential differences in estimated coefficients between species:

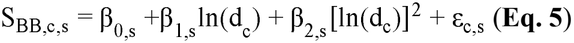

where S_BB,c,s_ is the forcing sensitivity at collection c of species s, d_c_ is the day of the season of collection c (days since August 1, with August 1 = 1), β_0_, β_1_, and β_2_, are species-specific fitted coefficients and ε_c,s_ is the residual error. The log transformation accounts for the faster change in sensitivity early in the season, and the quadratic term allows sensitivity to rise and decline. Because neither species-specific intercepts nor species-specific trajectories improved the fit (**Table S1**), a single curve was fitted across all four species, resulting in the final model:

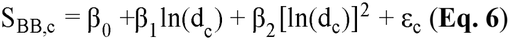

### Thermal sensitivity of deacclimation rates

The thermal sensitivity of deacclimation rates (“deacclimation sensitivity”; S_deacc,c_) was defined analogously to the forcing sensitivity. For each species and collection, the deacclimation rates (k_deacc_; °C d^-1^) of each warming treatment was expressed relative to that of the unheated control (+0.00 °C) at the same collection *c* as a percent change. Therefore, the sensitivity as the percent change in deacclimation rates with warming (% °C^-1^) was estimated as:

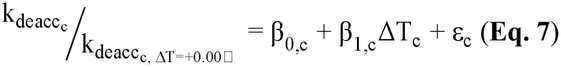

where β_0,c_ is the percent change in deacclimation rate at ΔT = 0 °C and β_1,c_ is the change in deacclimation rate (% °C^-1^) relative to the unheated control. The estimated slope was taken as the thermal sensitivity of deacclimation at collection c, resulting in one value per species and collection. Ambient plots were excluded, and S_deacc,c_ was estimated only for collection with at least four temperature levels.

To describe how S_deacc_ changed through the dormant season, the collection-level deacclimation sensitivity was modeled as a second-degree polynomial function of log-transformed collection date. Since observations belonged to four different species, we fitted first a full interaction model to test potential differences in estimated coefficients between species:

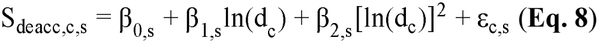

where S_deacc,c,s_ is the deacclimation sensitivity at collection c of species s, d_c_ is the day of the season of collection c (days since August 1, with August 1 = 1), β_0,s_, β_1,s_, and β_2,s_, are species-specific fitted coefficients and ε_c,s_ is the residual error. As in forcing, the log transformation accounts for the faster change in sensitivity early in the season, and the quadratic term allows the sensitivity to change in direction through the dormant season.

To test whether species differed, three nested models were compared using F-tests and AICc: fully species-specific trajectories, a shared trajectory with species-specific intercepts, and a pooled trajectory (**Table S2**). The pooled trajectory, which had the lowest AICc, was therefore used to describe the common seasonal pattern across species:

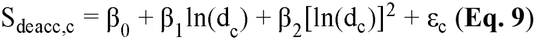

### Forcing requirement as a function of accumulated chill

For each species, the mean forcing requirements of each collection × treatment combination (the mean GDDs of cuttings that reached budbreak) was related to accumulated chill. Therefore, under the forcing conditions used here 1 day in forcing results in 22 GDDs (forcing temperature of 22 °C and T_base_ = 0 °C). Following the negative-exponential form used for chill-forcing relationships (Baumgarten *et al*., 2021; North *et al*., 2022), we first fitted the full model that allowed warming to modify this relationship:

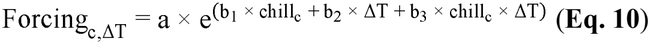

where Forcing_c,ΔT_ is the forcing requirement (GDDs) of collection *c* under warming ΔT, chill_c_ is the accumulated chill at collection c, ΔT is the measured warming of the treatment, a is the forcing requirement (GDDs) at zero chill (the intercept) and b_1_ (b < 0) is the rate at which forcing declines with chill, b_2_ is the effect of warming, and b_3_ is the interaction between warming and chill. Models were fitted by linear regression on log-transformed forcing requirement, back-transformed to the exponential form. Ambient plots were excluded from model fitting. Only cuttings that broke bud within the 90-day assay were included, and each species × collection × treatment combination required at least three cuttings that broke bud to be included in the analysis.

To test whether warming altered the chill-forcing relationship, the full model was compared, for each species, with a reduced model without the warming terms, using F-tests and AICc, retaining the simple model. For all four species, the warming terms did not improve the fit (**Table S3**), so forcing requirement was described by chill alone:

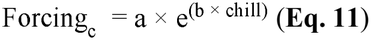

Chill requirement was estimated by solving **Eq. 11** for a forcing requirement of 330 GDDs (15 days under the forcing conditions used here).

### Effect of chill accumulation on deacclimation dynamics

The maximum deacclimation rate of each species at the forcing temperature T (max k_deaccT_; here T = 22 °C) was defined as the mean k_deacc_ across collections with more than 75 chill portions. Differences in max k_deacc,s22°C_ among species were tested by one-way ANOVA, followed by Tukey’s HSD [emmeans package; Lenth & Piaskowski (2026)].

Each rate was then divided by its species max k_deacc,s22°C_ to obtain the deacclimation potential (Ψ_deacc_) ranging from 0 (no responsiveness to forcing) to 1 (maximum responsiveness), following Kovaleski et al. (2018) and Kovaleski (2022). The relationship between Ψ_deacc_ and chill accumulation was described by a logistic regression, fitted as a generalized linear model with binomial error distribution and logit link using the *glm*() function in R. The full model allowed all coefficients to differ among species and with warming

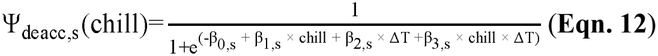

where s denotes species, chill is the accumulated chill in portions, and ΔT is the measured warming of the treatment. Models of decreasing complexity were compared with likelihood-ratio tests and AICc (**Table S4**): (i) the full model; (ii) species-specific intercepts and slopes without warming; (iii) species-specific intercepts with a shared slope; and (iv) a single curve for all species. The model with species-specific intercepts and a shared slope (iii) was retained as neither species-specific slopes nor warming significantly improved fit. The selected model was therefore:

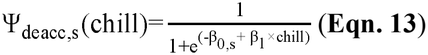

For comparison-purposes, the chill accumulation required for Ψ_deacc_ to reach the canonical values of 0.50 and 0.88 was calculated for each species (**Table S5**).

### Predicted time to budbreak using a cold hardiness framework

Given the similar seasonal trajectories for both forcing and deacclimation rates, we tested whether t_BB_ can be predicted from cold hardiness dynamics using **Eq. 1**:

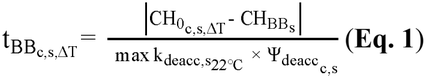

where t_BBc,s,ΔT_ is the predicted mean time to budbreak for collection *c*, species *s* and warming treatment ΔT. CH_0c,s,ΔT_ is the measured initial cold hardiness, CH_BBs_ is a species-specific cold hardiness at budbreak. max k_deacc,s22°C_ is the species-specific maximum deacclimation rate at the forcing temperature 22 °C, and Ψ_deaccc,s_ is the deacclimation potential predicted from **Eq. 13** for the chill accumulated at collection time *c* for species *s*.

CH_BBs_ was estimated from the Ambient plots only. For each collection with both deacclimation and budbreak data, we rearranged **Eq. 1** using the observed mean time to budbreak (t_BBc,s,obs_) and averaged the resulting values per species:

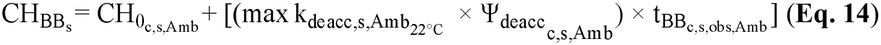

where t_BBc,s,obs_ is the observed mean time to budbreak. Predictions from **Eq. 1** therefore used only the measured CH_0c,s,ΔT_ and the chill accumulated at collection *c*, with max k_deacc,s22°C_ and CH_BBs_ as species-specific constants (**Table S6**).

Predictions for the warmed plots therefore depended only on the measured CH_0c,s,ΔT_, the chill accumulated at collection c, and two species-specific constants, CH_BBs_ and max k_deacc,s22°C_ (**Table S6**). Because the Ambient plots were used estimating CH_BBs_, they were excluded from t_BBc,s,ΔT_ predictions, so the parameters were estimated independently of the data used to test them.

Collection × treatment combinations were included only when more than five cuttings reached budbreak. Predictions were capped at 90 days, the length of the budbreak assays, and set to zero when initial cold hardiness was already below CH_BBs_. Relationship between predicted and observed t_BB_ was assessed with Pearson’s correlation (r^2^), root-mean-square error (RMSE), and mean bias (predicted − observed), by species and with all species pooled. Metrics were calculated for all collections and for collections with predicted Ψ_deacc_ ≥ 0.25 (**Table S7**).

## Acknowledgments

This work is partially supported by the National Institute of Food and Agriculture, United States Department of Agriculture, McIntire Stennis projects 7002619 and 1027327, and by the Office of the Vice Chancellor for Research at the University of Wisconsin–Madison with funding from the Wisconsin Alumni Research Foundation. This material is based upon work supported by the U.S. Department of Energy, Office of Science, Office of Biological and Environmental Research. Oak Ridge National Laboratory is managed by UT-Battelle, LLC, for the U.S. Department of Energy under contract DE-AC05-00OR22725. The SPRUCE experiment is a collaborative research effort between ORNL and the USDA Forest Service.

## Funding

National Institute of Food and Agriculture, United States Department of Agriculture, McIntire Stennis projects 7002619 and 1027327 (APK)

United States Department of Energy, Office of Science, Office of Biological and Environmental Research

## Author contributions

Conceptualization: APK, PJH; Data Curation: FC-A, APK; Formal Analysis: FC-A, APK; Funding Acquisition: APK, PJH; Investigation: FC-A, EK, MGN, APK; Resources: FC-A, EK, MGN, APK, KJP, MPG; Supervision: APK; Visualization: FC-A, EK, APK; Writing – original draft: FC-A, APK; Writing – review & editing: APK, MGN, EK, KJP, MPG, PJH.

## Data, code, and materials availability

All data and code supporting this study are currently available on GitHub (https://github.com/francamposarguedas/Dormancy_SPRUCE.git) and will be archived in the ESS-DIVE repository (https://ess-dive.lbl.gov/) upon acceptance, where a permanent DOI will be assigned. The ESS-DIVE repository meets FAIR data principles and satisfies public data availability requirements for DOE-funded research.

## Supplementary Materials

Figs. S1 to S13

Tables S1 to S7

Notes S1 to S4

