## Supplementary Materials for "Whole-ecosystem warming shifts dormancy timing but not chill-dependent dormancy dynamics in boreal plants"

**This file includes:**

Supplementary figures: **Figs. S1** to **S13**

Supplementary tables: **Tables S1** to **S7**

Supplementary notes: **Notes S1** to **S4**

### Supplementary figures

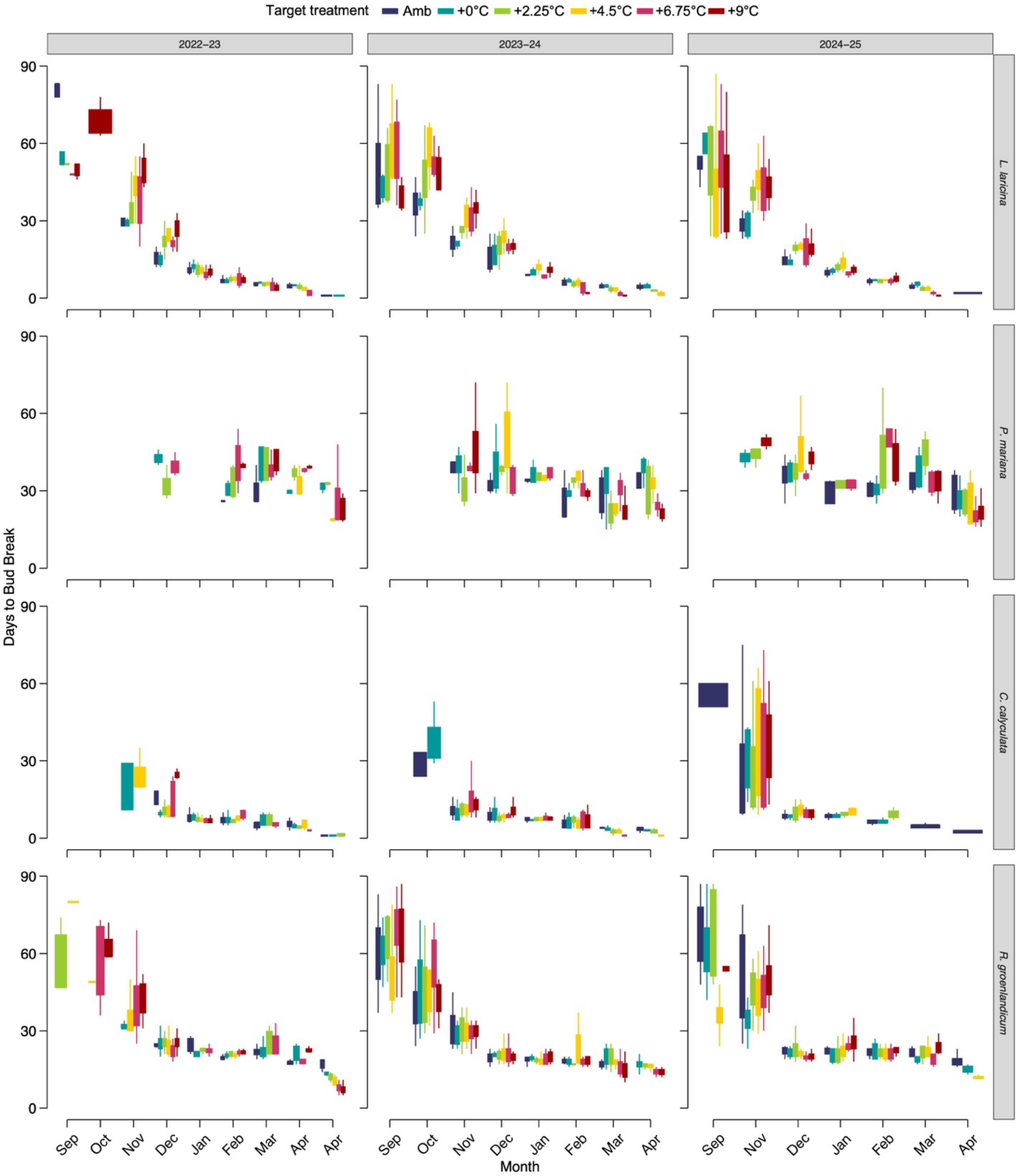


**Figure S1. Days to budbreak for all four species by collection** shown by month (September–April) for three consecutive dormant seasons (2022–23, 2023–24 and 2024–25). Within each month, boxplots are grouped by target warming treatment (Amb, +0.00, +2.25, +4.50, +6.75, and +9.00°C above ambient).

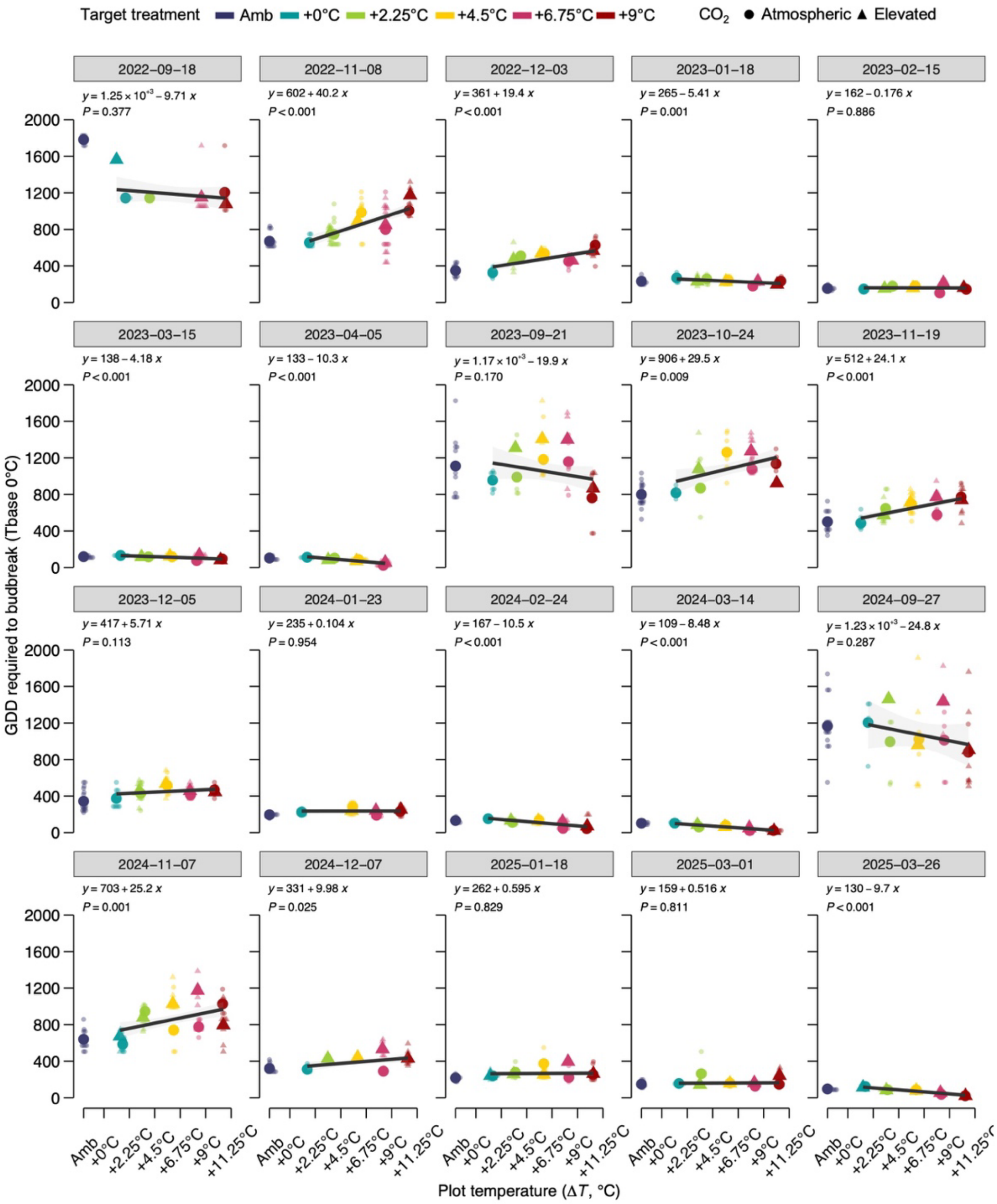


**Figure S2. Forcing (GDD) required for budbreak as a function of warming treatment in *Larix laricina*.** Each panel represents one collection date. Small points show individual buds and large points show plot means; colors indicate target warming treatments (Ambient, +0.00, +2.25, +4.50, +6.75 and +9.00°C), and shapes indicate $CO_2$ treatment (circles, atmospheric; triangles, elevated). Black lines show linear regressions of forcing requirement on $\Delta T$; ambient plots are shown but not included in the regressions. Regression equations and p-values are shown in each panel; the slope represents the thermal sensitivity of forcing ($\Delta GDD\ °C^{-1}$).

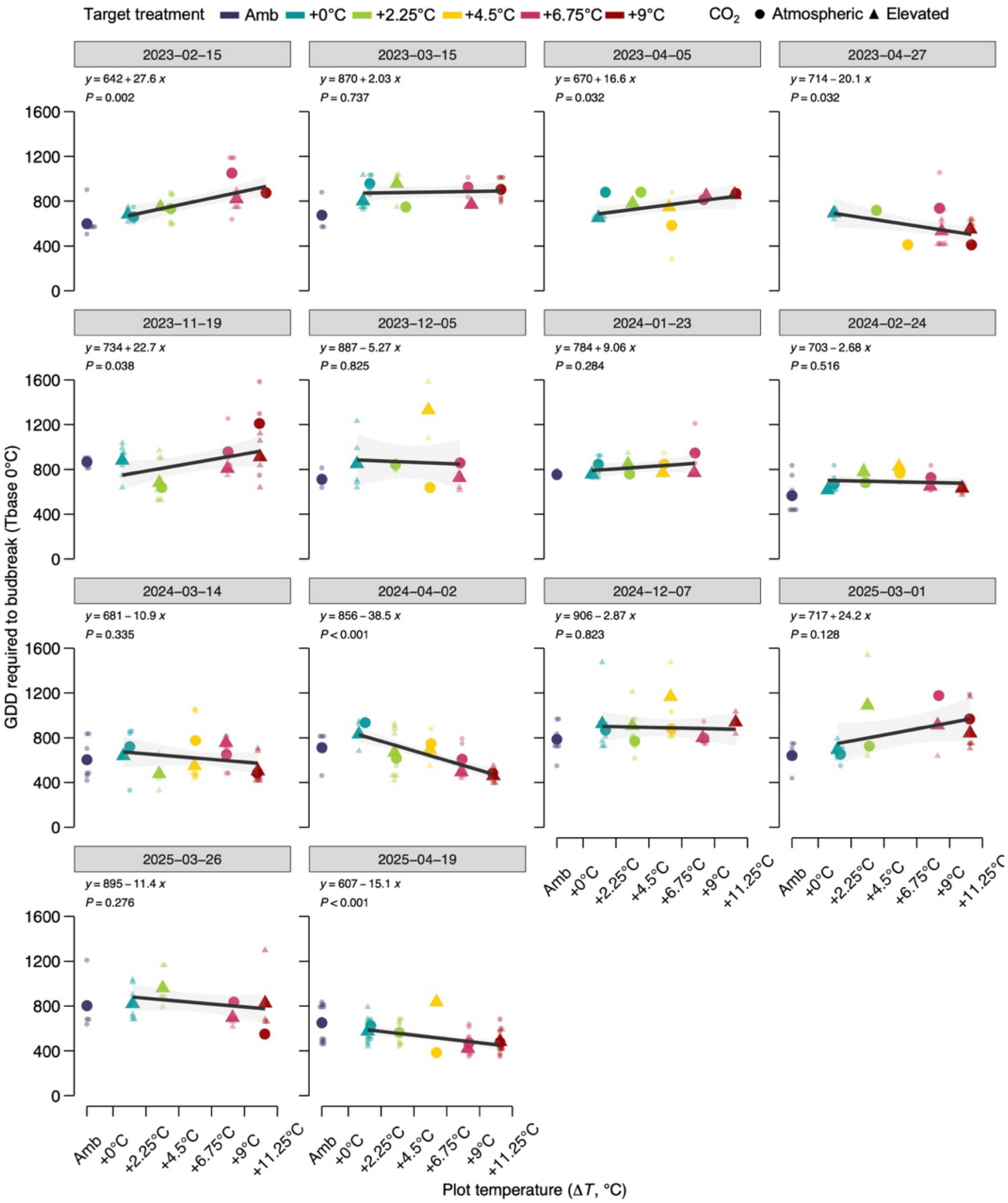



**Figure S3. Forcing (GDD) required for budbreak as a function of warming treatment in *Picea mariana*.** Each panel represents one collection date. Small points show individual buds and large points show plot means; colors indicate target warming treatments (Ambient, +0.00, +2.25, +4.50, +6.75 and +9.00°C), and shapes indicate $CO_2$ treatment (circles, atmospheric; triangles, elevated). Black lines show linear regressions of forcing requirement on $\Delta T$; ambient plots are shown but not included in the regressions. Regression equations and p-values are shown in each panel; the slope represents the thermal sensitivity of forcing ($\Delta GDD\ °C^{-1}$).

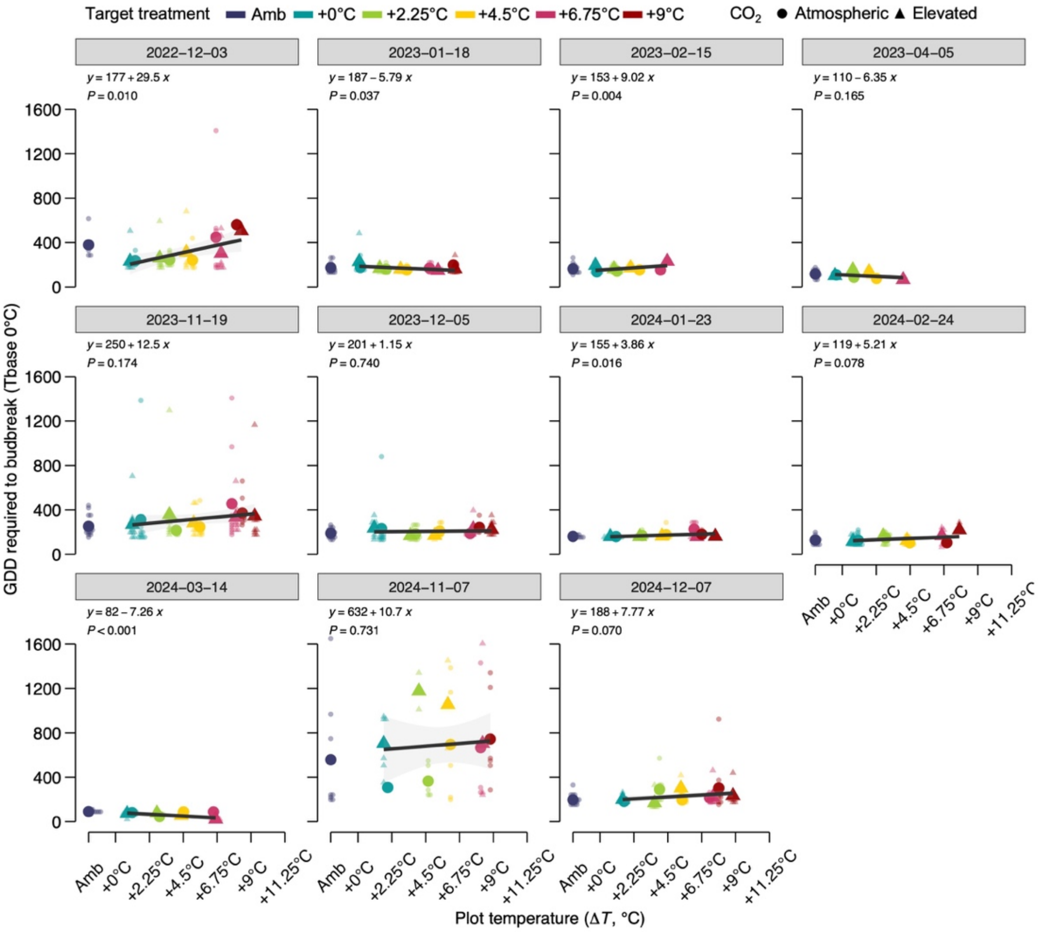


**Figure S4. Forcing (GDD) required for budbreak as a function of warming treatment in *Chamaedaphne calyculata*.** Each panel represents one collection date. Small points show individual buds and large points show plot means; colors indicate target warming treatments (Ambient, +0.00, +2.25, +4.50, +6.75 and +9.00°C), and shapes indicate $CO_2$ treatment (circles, atmospheric; triangles, elevated). Black lines show linear regressions of forcing requirement on $\Delta T$; ambient plots are shown but not included in the regressions. Regression equations and p-values are shown in each panel; the slope represents the thermal sensitivity of forcing ($\Delta GDD\ °C^{-1}$).

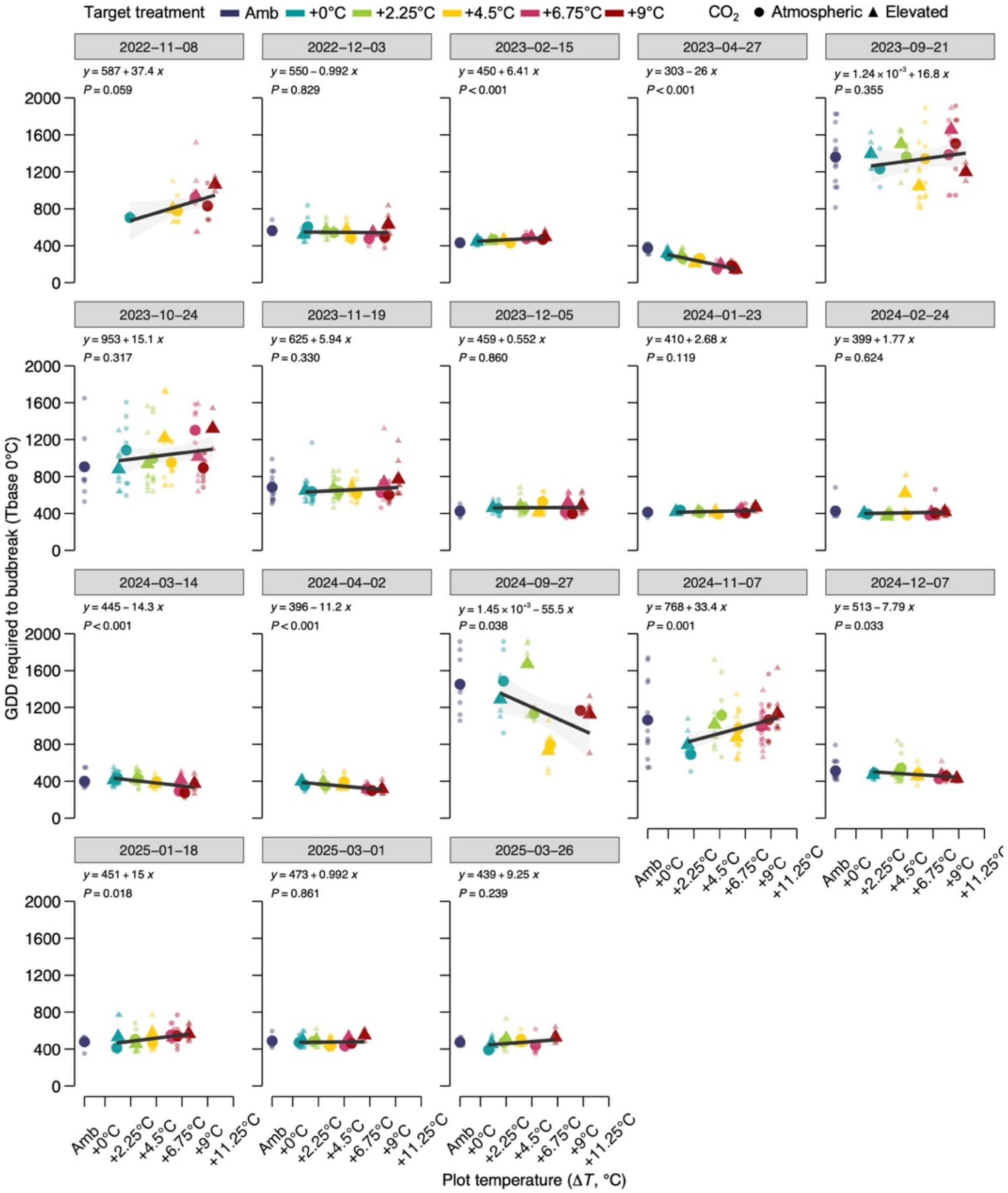


**Figure S5. Forcing (GDD) required for budbreak as a function of warming treatment in *Rhododendron groenlandicum*.** Each panel represents one collection date. Small points show individual buds and large points show plot means; colors indicate target warming treatments (Ambient, +0.00, +2.25, +4.50, +6.75 and +9.00°C), and shapes indicate $CO_2$ treatment (circles, atmospheric; triangles, elevated). Black lines show linear regressions of forcing requirement on ΔT; ambient plots are shown but not included in the regressions. Regression equations and p-values are shown in each panel; the slope represents the thermal sensitivity of forcing ($\Delta GDD\ °C^{-1}$).

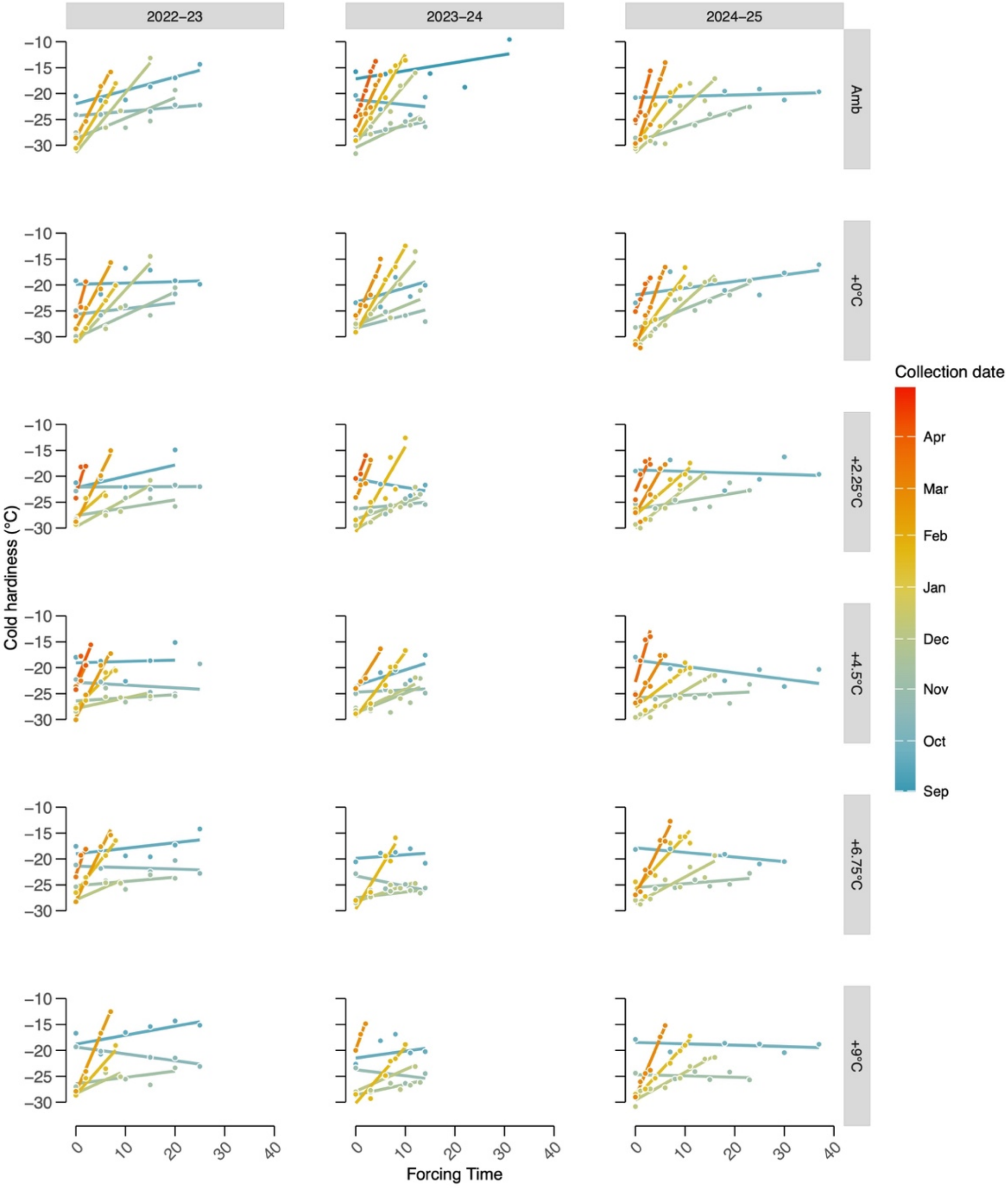


**Figure S6. Deacclimation of *Larix laricina* under contrasting warming treatments and dormant seasons.** Cold hardiness (°C) is shown as a function of time under forcing conditions (22°C, 16-h day/8-h night) for each collection. Columns represent dormant seasons (2022–23, 2023–24 and 2024–25), and rows represent warming treatments (Ambient, +0.00, +2.25, +4.50, +6.75 and +9.00°C). Points show cold hardiness means and lines show linear regressions for each collection, whose slopes represent the deacclimation rate ($k_{deacc}$, °C $d^{-1}$). Colors indicate collection date.

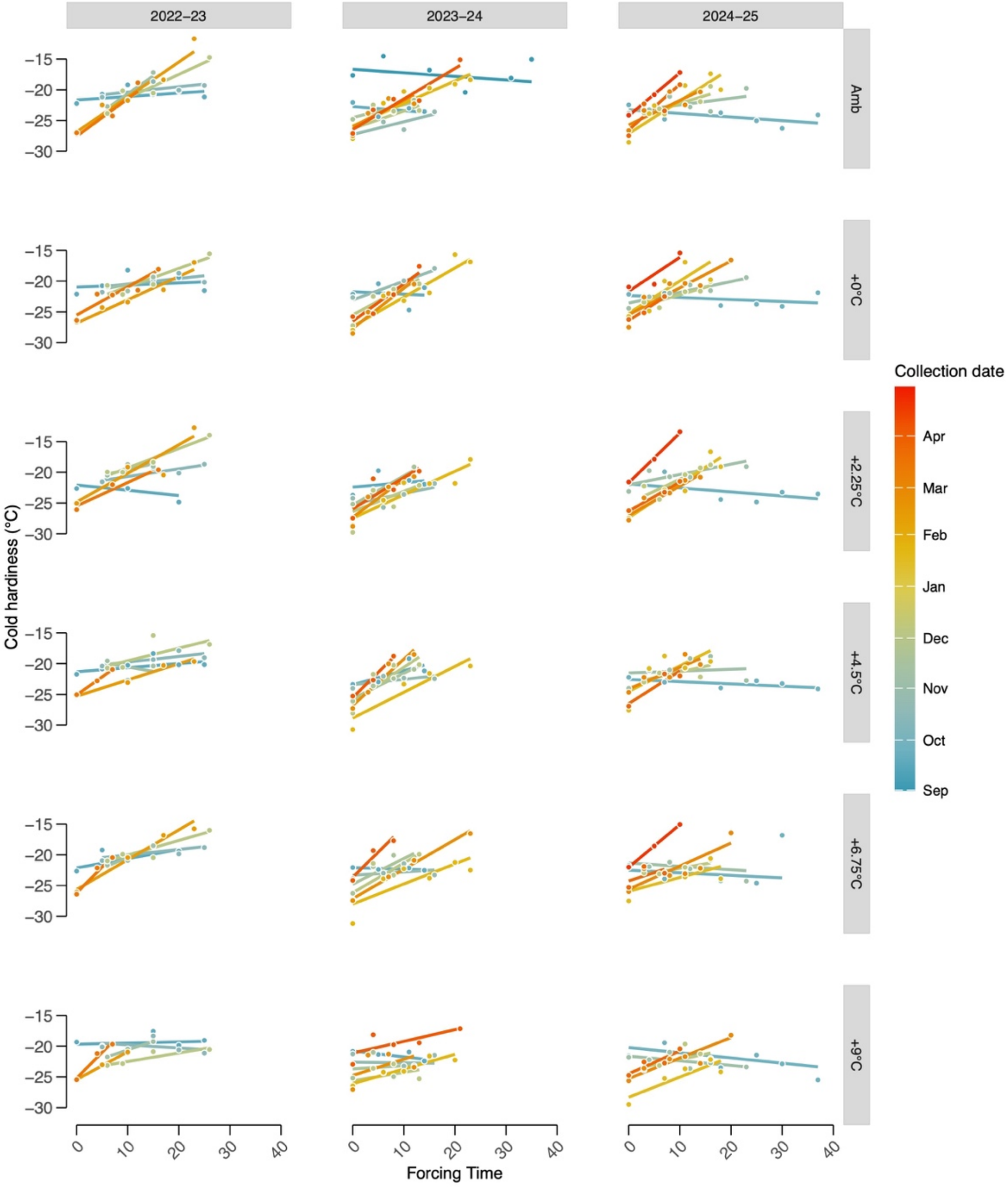


**Figure S7. Deacclimation of *Picea mariana* under contrasting warming treatments and dormant seasons.** Cold hardiness (°C) is shown as a function of time under forcing conditions (22°C, 16-h day/8-h night) for each collection. Columns represent dormant seasons (2022–23, 2023–24 and 2024–25), and rows represent warming treatments (Ambient, +0.00, +2.25, +4.50, +6.75 and +9.00°C). Points show cold hardiness means and lines show linear regressions for each collection, whose slopes represent the deacclimation rate ($k_{deacc}$, °C $d^{-1}$). Colors indicate collection date.

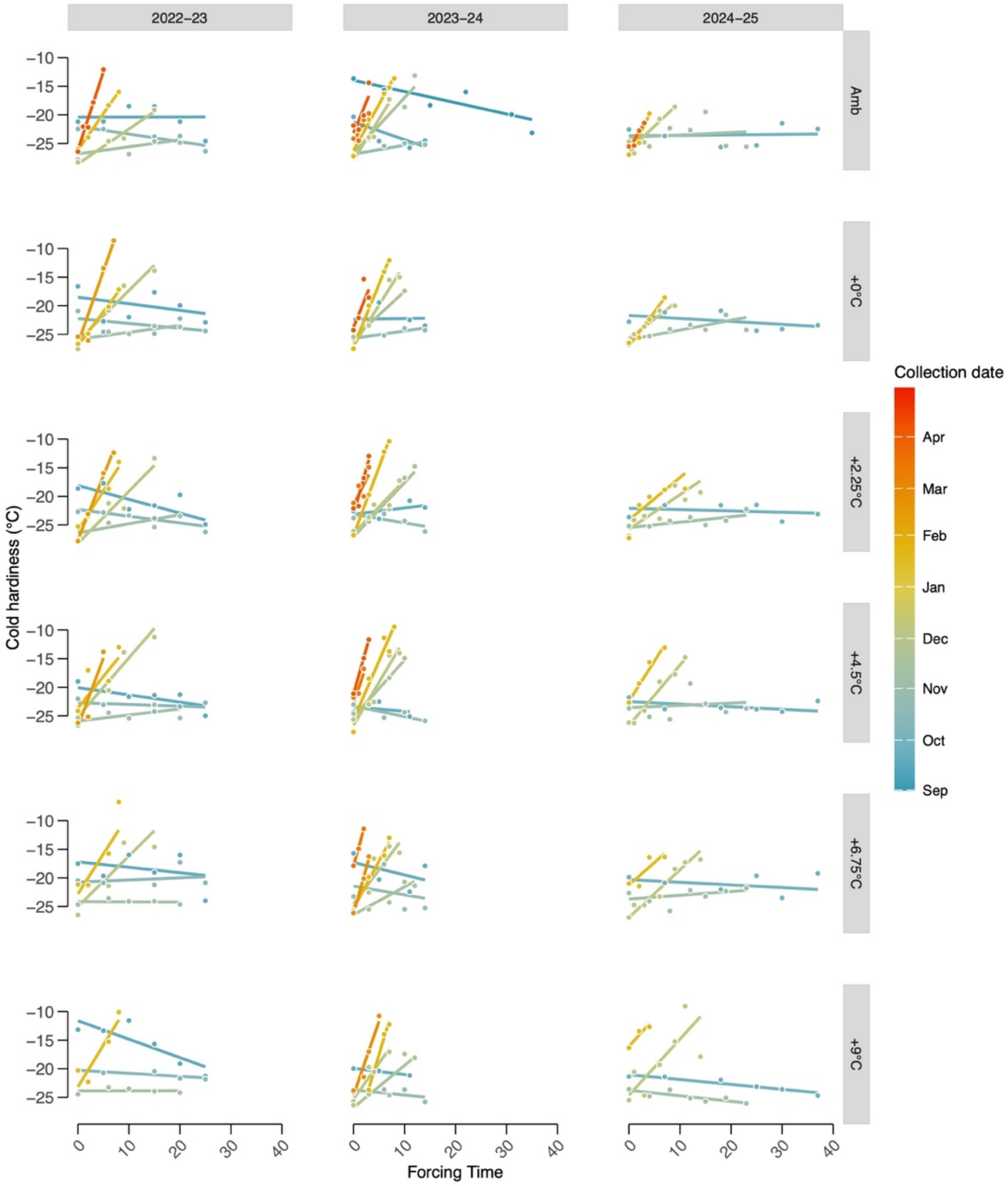


**Figure S8. Deacclimation of *Chamaedaphne calyculata* under contrasting warming treatments and dormant seasons.** Cold hardiness (°C) is shown as a function of time under forcing conditions (22°C, 16-h day/8-h night) for each collection. Columns represent dormant seasons (2022–23, 2023–24 and 2024–25), and rows represent warming treatments (Ambient, +0.00, +2.25, +4.50, +6.75 and +9.00°C). Points show cold hardiness means and lines show linear regressions for each collection, whose slopes represent the deacclimation rate ($k_{deacc}$, °C $d^{-1}$). Colors indicate collection date.

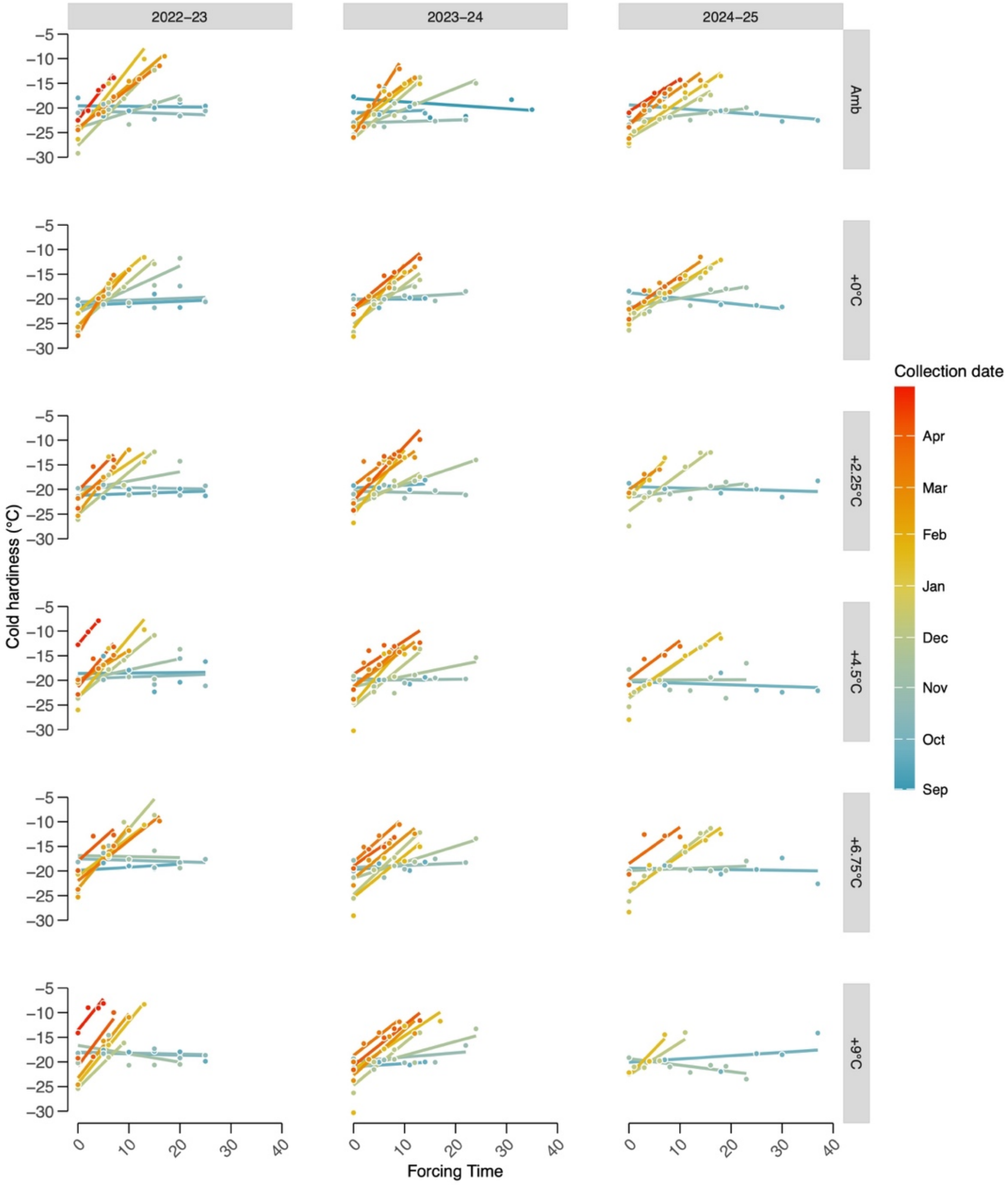


**Figure S9. Deacclimation of *Rhododendron groenlandicum* under contrasting warming treatments and dormant seasons.** Cold hardiness (°C) is shown as a function of time under forcing conditions (22°C, 16-h day/8-h night) for each collection. Columns represent dormant seasons (2022–23, 2023–24 and 2024–25), and rows represent warming treatments (Ambient, +0.00, +2.25, +4.50, +6.75 and +9.00°C). Points show cold hardiness means and lines show linear regressions for each collection, whose slopes represent the deacclimation rate ($k_{deacc}$, °C $d^{-1}$). Colors indicate collection date.

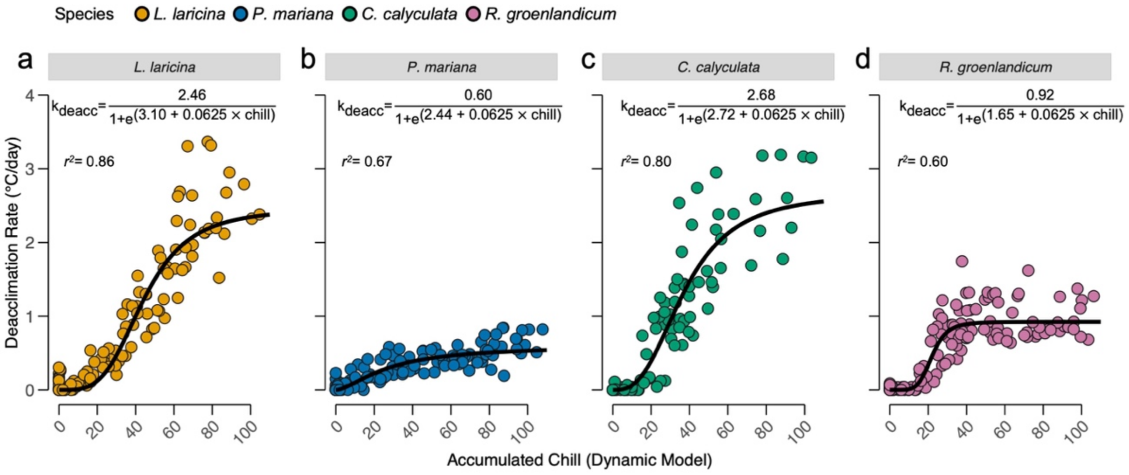


**Figure S10. Deacclimation rate ($k_{deacc}$, °C $d^{-1}$) as a function of accumulated chill (Dynamic Model chill portions**) for (**a**) *L. laricina*, (**b**) *P. mariana*, (**c**) *C. calyculata* and (**d**) *R. groenlandicum*. Curves show predicted rates at the forcing temperature (22 °C), calculated by multiplying the deacclimation potential predicted by the selected binomial model (**Eq. 13**; **Table S4, S5**) by each species’ maximum deacclimation rate (**Table S6**).

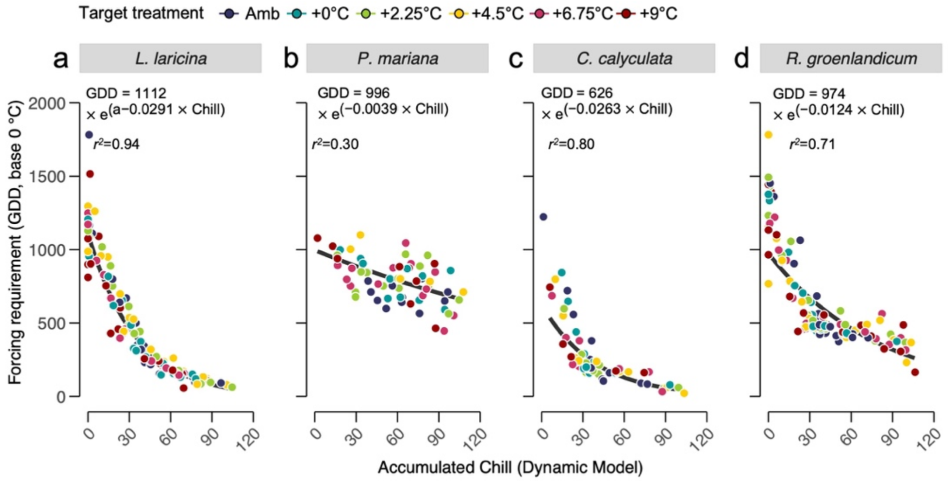


**Figure S11. Relationship between accumulated chill (Dynamic Model) and mean days to budbreak under forcing conditions**, all seasons combined for (**a**) *L. laricina*, (**b**) *P. mariana*, (**c**) *C. calyculata* and (**d**) *R. groenlandicum*. Species-specific relationship between chill accumulation and mean days to budbreak under forcing conditions. Points represent species-level means per collection date and colored by warming treatment. Lines are fitted exponential decay models. Equations and pseudo-$R^2$ values are shown for each fitted model. The coefficients of the species-specific models relating accumulated chill (Dynamic Model chill portions) to growing degree-days and time to budbreak are shown in **Tables S3.**

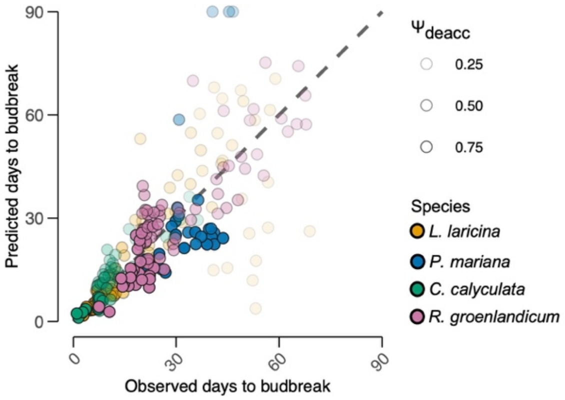


**Figure S12.** Observed vs. predicted days to budbreak, where predictions come from initial cold hardiness, cold hardiness at budbreak, and deacclimation rate (**Eq. 1**) using all data points.

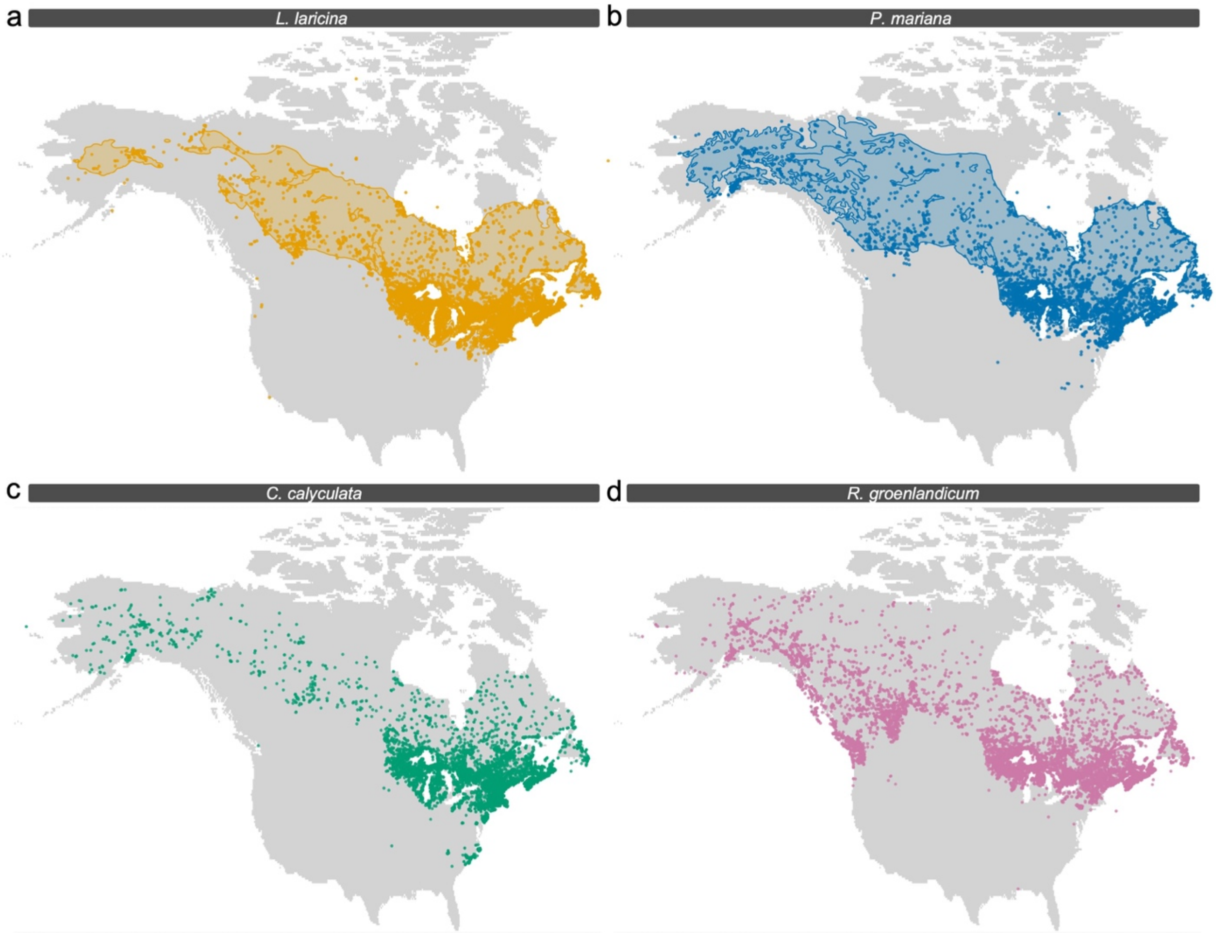


**Figure S13.** Distribution ranges of the four study species: (a) *L. laricina*, (b) *P. mariana*, (c) *C. calyculata* and (d) *R. groenlandicum*. Shaded polygons show the native ranges of the overstory species (a, b) from Little's Atlas of United States Trees (Little & Viereck, 1971), compiled by Fryer (2018) . Range polygons were not available for the understory species. Points show georeferenced occurrence records for all four species from the Global Biodiversity Information Facility (GBIF.org, 2026a-d).

### Supplementary tables

**Table S1. Model comparison for the thermal sensitivity of forcing ($S_{BB}$, GDD $°C^{-1}$) as a function of species and collection timing (log day of season).** Blank cells indicate terms not included in the model. The selected model is shown in bold.

| Model | Variables | | | | | Adj $r^2$ | AICc |
|---|---|---|---|---|---|---|---|
| | **Species** | **Timing** | **$Timing^2$** | **Species × Timing** | **Species × $Timing^2$** | | |
| $M1_{S\_TBB}$ | 0.98 | <0.001 | <0.001 | 0.73 | 0.72 | 0.24 | 542.53 |
| $M2_{S\_TBB}$ | 0.98 | <0.001 | <0.001 | | | 0.28 | 528.42 |
| **$M3_{S\_TBB}$** | | **<0.001** | **<0.001** | | | **0.32** | **521.30** |

**Table S2. Model comparison for the thermal sensitivity of deacclimation rate ($S_{deacc}$) as a function of species and collection timing (log day of season).** Values are p-values; blank cells indicate terms not included in the model. The selected model is shown in bold.

| Model | Variables | | | | | Adj $r^2$ | AICc |
|---|---|---|---|---|---|---|---|
| | **Species** | **Timing** | **$Timing^2$** | **Species × Timing** | **Species × $Timing^2$** | | |
| $M1_{S\_deacc}$ | 0.95 | <0.01 | <0.01 | 0.01 | 0.02 | 0.22 | 417.49 |
| $M2_{S\_deacc}$ | 0.96 | <0.01 | <0.01 | | | 0.06 | 417.53 |
| **$M3_{S\_deacc}$** | | **<0.01** | **<0.01** | | | **0.10** | **410.39** |

**Table S3. Model comparison for the relationship between accumulated chill (Dynamic Model) and forcing requirement (GDD) for each species.** Models take the form Forcing = $a \times e^{(b \times chill)}$. M1 adds warming ($\Delta T$) and its interaction with chill to the global model (M2). Values are p-values; blank cells indicate terms not included in the model. Sample sizes: *L. laricina* n = 87, *P. mariana* n = 53, *C. calyculata* n = 51, *R. groenlandicum* n = 92. The selected model is shown in bold.

| Species | Model | Variables | | | Pseudo-$r^2$ | AICc |
|---|---|---|---|---|---|---|
| | | **Chill** | **$\Delta T$** | **Chill × $\Delta T$** | | |
| *L. laricina* | $M1_{Forcing}$ | <0.001 | 0.15 | 0.77 | 0.94 | –17.32 |
| | **$M2_{Forcing}$** | **<0.001** | | | **0.94** | **–19.54** |
| *P. mariana* | $M1_{Forcing}$ | <0.001 | 0.97 | 0.33 | 0.27 | –32.35 |
| | **$M2_{Forcing}$** | **<0.001** | | | **0.29** | **–36.09** |

| | | | | | | |
|---|---|---|---|---|---|---|
| *C. calyculata* | $M1_{Forcing}$ | <0.001 | 0.65 | 0.92 | 0.78 | 43.14 |
| | $\mathbf{M2}_{Forcing}$ | **<0.001** | | | **0.79** | **38.55** |
| *R. groenlandicum* | $M1_{Forcing}$ | <0.001 | 0.20 | 0.17 | 0.71 | 16.38 |
| | $\mathbf{M2}_{Forcing}$ | **<0.001** | | | **0.70** | **15.56** |

**Table S4. Comparison of logistic models of deacclimation potential ($\Psi_{deacc}$) as a function of accumulated chill, species and warming (ΔT), fitted as logistic GLMs.** Values are Type II likelihood-ratio test p-values; blank cells indicate terms not included in the model. The selected model is shown in bold.

| **Model** | **Variables** | | | | | | | **Pseudo-$r^2$** | **AICc** |
|---|---|---|---|---|---|---|---|---|---|
| | **Species** | **ΔT** | **Chill** | **Species × ΔT** | **Chill × ΔT** | **Chill × Species** | **Chill × Species × ΔT** | | |
| $M1_{\Psi deacc}$ | <0.01 | 0.22 | <0.001 | 0.94 | 0.85 | 0.14 | 0.83 | 0.75 | 238.10 |
| $M2_{\Psi deacc}$ | <0.01 | | <0.001 | | | 0.10 | | 0.74 | 227.33 |
| $\mathbf{M3}_{\Psi deacc}$ | **<0.01** | | **<0.001** | | | | | **0.71** | **233.44** |

**Table S5. Species-specific parameter estimates for deacclimation potential** ($\Psi_{deacc}$) as a function of accumulated chill (Dynamic model). $chill_{50}$ and $chill_{88}$, chill accumulation at which $\Psi_{deacc}$ reaches 0.50 and 0.88 (**Eq. 13**).

| **Species** | **Intercept** | **Slope** | $\mathbf{chill_{50}}$ | $\mathbf{chill_{88}}$ | $\mathbf{r^2}$ |
|---|---|---|---|---|---|
| *L. laricina* | –3.10 | 0.062 | 49.7 | 81.6 | 0.92 |
| *P. mariana* | –2.44 | 0.062 | 39.1 | 71.0 | 0.65 |
| *C. calyculata* | –2.72 | 0.062 | 43.5 | 75.4 | 0.83 |
| *R. groenlandicum* | –1.65 | 0.062 | 26.4 | 58.3 | 0.74 |

**Table S6. Species-specific constants used to predict time to budbreak (Eq. 1).** $\max k_{\mathrm{deacc},s_{22°C}}$, mean deacclimation rate across collections with > 75 chill portions. Different letters indicate significant differences among species (Tukey HSD, $p < 0.05$). $CH_{BB}$, cold hardiness at budbreak, calculated using data from Ambient plots and averaged across collection (**Eq. 14**).

| Species | $\max k_{deacc_{22}}$ (°C $d^{-1}$) | $CH_{BB}$ (°C) |
| --- | --- | --- |
| *L. laricina* | 2.46 **a** | –16.3 |
| *P. mariana* | 0.60 **c** | –12.7 |
| *C. calyculata* | 2.68 **a** | –15.1 |
| *R. groenlandicum* | 0.92 **b** | –10.2 |

**Table S7. Performance of the cold hardiness framework (Eq. 1) in predicting time to budbreak (days) for all collections and for collections with $\Psi_{\mathrm{deacc}} \geq 0.25$.** $R^2$, coefficient of determination between observed and predicted values; RMSE, root mean square error (days); Bias, mean of predicted - observed (days).

| Species | Model | n | $r^2$ | RMSE | Bias |
| --- | --- | --- | --- | --- | --- |
| *L. laricina* | All collections | 83 | 0.54 | 13.95 | –0.8 |
| | $\Psi_{\mathrm{deacc}} \geq 0.25$ | 42 | 0.74 | 2.64 | –0.91 |
| *P. mariana* | All collections | 27 | 0.27 | 19.14 | –1.55 |
| | $\Psi_{\mathrm{deacc}} \geq 0.25$ | 24 | 0.04 | 12.19 | –7.47 |
| *C. calyculata* | All collections | 45 | 0.78 | 4.12 | 1.29 |
| | $\Psi_{\mathrm{deacc}} \geq 0.25$ | 34 | 0.62 | 2.98 | 0.8 |
| *R. groenlandicum* | All collections | 86 | 0.75 | 8.36 | –0.14 |
| | $\Psi_{\mathrm{deacc}} \geq 0.25$ | 70 | 0.47 | 7.01 | –0.77 |
| All species | All collections | 241 | 0.61 | 11.67 | –0.26 |
| | $\Psi_{\mathrm{deacc}} \geq 0.25$ | 170 | 0.67 | 6.69 | –1.44 |

### Supplementary notes

#### Note S1. Completeness of budbreak

For each species × collection × treatment combination, each bud was classified in a categorical scoring variable as budbreak, no budbreak, or desiccated. Budbreak (BB) was expressed as the percentage of assessed buds that broke:

$$\mathrm{BB\%} = 100 \times \frac{\mathrm{n}_1}{\mathrm{n}_1 + \mathrm{n}_0 + \mathrm{n}_{-1}}$$

where $\mathrm{n}_1$, $\mathrm{n}_0$, and $\mathrm{n}_{-1}$ are the numbers of buds with budbreak, no budbreak, and desiccation. Desiccated buds were kept in the denominator, so the metric treats desiccation as a no budbreak outcome, resulting in a conservative estimate of budbreak.

Budbreak percentage was low and inconsistent at early-season collections. After midwinter, *C. calyculata* and *R. groenlandicum* followed an inverted-U trajectory in which budbreak declined, while *P. mariana* remained low and variable throughout (**Fig. S1.1**). Several of these reductions in budbreak appear to be mediated by desiccation under the abrupt transition from field to forcing conditions. In *P. mariana*, freeze–thaw events may have disrupted the water column in the xylem vessels, as reported in other species (Baumgarten et al., 2021), and the sharp change from treatment to growth-chamber conditions may have been excessive for the species to acclimate, lowering budbreak regardless of warming treatment.

In the understory, the interaction of reduced snow cover, low temperatures, and desiccation in the field likely contributed to reduced late season budbreak, particularly under warming (Neuner et al., 1999; Richardson et al., 2018, 2024). This effect was more pronounced in *C. calyculata* than in *R. groenlandicum*. We hypothesize that this difference reflects distinct bud morphologies: the protected, compound inflorescence buds of *R. groenlandicum* may better buffer against the loss of individual flower primordia than the simpler, individual naked flower buds of *C. calyculata*.

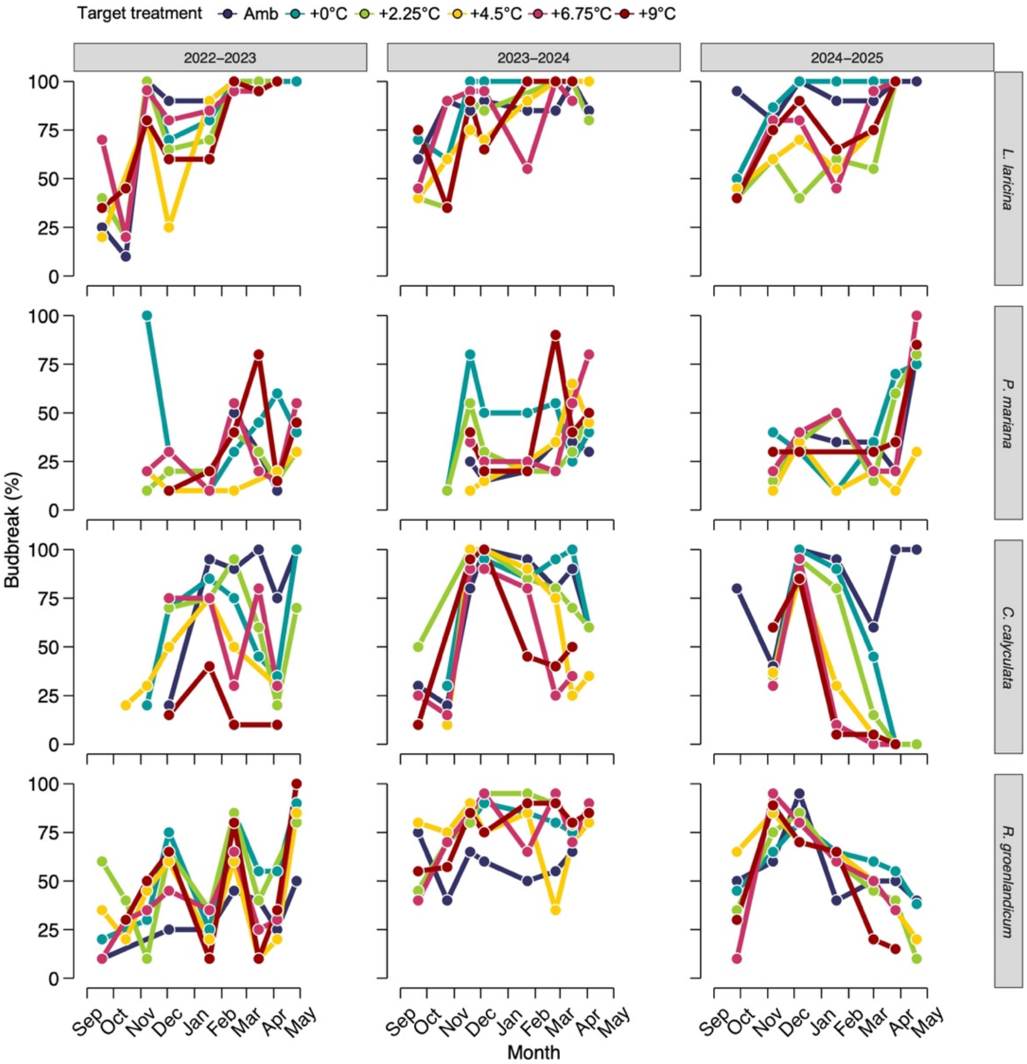


**Figure S1.1. Budbreak completeness for all species and seasons.** Budbreak percentage per collection and warming treatment and for the four species across three dormant seasons (2022-23, 2023-24, 2024-25).

#### Notes S2. Model testing the effect of $CO_2$ on time to budbreak

To test whether elevated $CO_2$ altered time to budbreak or its response to warming, we fitted linear models with warming, $CO_2$ concentration, collection, and all their interactions as fixed effects. Because each target treatment has one ambient-$CO_2$ and one elevated- $CO_2$ enclosure, the response was the mean $t_{BB}$ of each enclosure (plot) at each collection. Ambient (non-enclosed) plots were excluded. A species × collection × treatment combination was included only if both enclosures of the same temperature with different $CO_2$ levels had more than five cuttings that broke bud. Fitting a stable warming slope also requires several temperature levels, so analyses were restricted to species × collection combinations with at least three temperature levels in both $CO_2$ groups with more than five cuttings breaking bud. This retained 10 (*L. laricina*), 6 (*C. calyculata*), and 13 (*R. groenlandicum*) collections. *P. mariana* was not included in the model due to limited budbreak.

The full model ($M1_{TBB}$) included:

$$
\begin{aligned}
t_{BB_{cij}} = {} & \beta_0 + \beta_1\, \Delta T_i + \beta_2\, CO_{2j} + \beta_3 \left(\Delta T_i \times CO_{2j}\right) + \beta_4\, \text{Collection}_c + \\
& \beta_5 (\Delta T_i \times \text{Collection}_c) + \beta_6 \left(CO_{2j} \times \text{Collection}_c\right) + \beta_7 \left(\Delta T_i \times CO_{2j} \times \text{Collection}_c\right) + \varepsilon_{cij}
\end{aligned}
$$

where, $t_{BB_{cij}}$ is the mean time to budbreak for amount of warming $i$, and $CO_2$ level $j$ at the time of collection $c$. $\beta_0$ is the overall intercept, while $\beta_1$, $\beta_2$ and $\beta_3$ are the fixed effects of warming treatment, $CO_2$, and their interaction, respectively. $\beta_4$ represents differences in baseline in TBB among collections; $\beta_5$, $\beta_6$, and $\beta_7$ represent collection-specific differences in warming treatment and $CO_2$; and $\varepsilon_{cij}$ is the residual error term. $M1_{tBB}$ was simplified into $M2_{TBB}$ by removing $CO_2$ interactions ($M2_{tBB}$: $\Delta T$ + Collection + $\Delta T$ × Collection + $CO_2$) and then into $M3_{TBB}$ by removing $CO_2$ altogether ($M3_{tBB}$: $\Delta T$ + Collection + $\Delta T$ × Collection). All models were evaluated based on $p$-values for individual parameter estimates and based on AIC. $CO_2$ had no significant main effect or interaction in any species, and removing $CO_2$ terms did not reduce model performance (**Table S2.1**), therefore $CO_2$ was excluded from all further analyses of time to budbreak.

**Table S2.1. Summary of linear model results for time to budbreak responses to different environmental variables across three species.** Linear models of time to budbreak as a function of temperature treatment ($\Delta T$), $CO_2$, and collection. Values shown for each variable are *p*-values from ANOVA tests. Absent *p*-values indicate variable is not included in the model. Adjusted $R^2$ represents the proportion of variance explained by fixed effects. AICc is the Akaike Information Criterion corrected for small sample size.

| Species | Model | Environmental variables | | | | | | | Adj. $r^2$ | AICc |
|---|---|---|---|---|---|---|---|---|---|---|
| | | $\Delta T$ | $CO_2$ | Collection | $\Delta T \times CO_2$ | $\Delta T \times$ Collection | $CO_2 \times$ Collection | $\Delta T \times CO_2 \times$ Collection | | |
| *L. laricina* | $M1_{tBB}$ | 0.25 | 0.24 | <0.001 | 0.12 | <0.01 | 1.00 | 0.99 | 0.96 | 330.79 |
| | $M2_{tBB}$ | 0.18 | 0.17 | <0.001 | | <0.001 | | | 0.97 | 307.07 |
| | $M3_{tBB}$ | 0.2 | | <0.001 | | <0.001 | | | 0.97 | 307.80 |
| *C. calyculata* | $M1_{tBB}$ | 0.09 | 0.69 | <0.001 | 0.28 | 0.41 | 0.99 | 0.89 | 0.59 | 234.86 |
| | $M2_{tBB}$ | 0.05 | 0.66 | <0.001 | | 0.29 | | | 0.67 | 219.23 |
| | $M3_{tBB}$ | 0.05 | | <0.001 | | 0.28 | | | 0.68 | 217.50 |
| *R. groenlandicum* | $M1_{tBB}$ | 0.76 | 0.25 | <0.001 | 0.06 | <0.01 | 0.40 | 0.64 | 0.95 | 547.87 |
| | $M2_{tBB}$ | 0.71 | 0.25 | <0.001 | | <0.01 | | | 0.95 | 537.54 |
| | $M3_{tBB}$ | 0.71 | | <0.001 | | <0.01 | | | 0.95 | 537.32 |

*Collections retained: L. laricina n = 9; C. calyculata n = 6; R. groenlandicum n = 13.*

#### Notes S3. Model testing the effect of $CO_2$ on deacclimation rates

To assess the combined effects of warming treatment ($\Delta T$) and elevated $CO_2$ to deacclimation rates (${k_{deacc}}_{\text{cij}}$), we fitted a linear model using the *lm* function in R. The model included warming treatment ($\Delta T_i$), $CO_2$ concentration ($\text{CO}_{2_j}$) and collection period ($\text{Collection}_c$) as fixed effects, along with interactions between all. Fitting a reliable warming treatment slope requires more than a single pair of points per group; we therefore restricted this analysis to Species × Collection combinations in which both $CO_2$ levels were represented across four warming treatment levels. This retained 13 (*L. laricina*), 18 (*P. mariana*), 12 (*C. calyculata*), and 16 (*R. groenlandicum*)

The full model ($\text{M1}_{\text{deacc}}$) included:

$$
\begin{aligned}
{k_{deacc}}_{\text{cij}} = \beta_0 + \beta_1 \, \Delta \text{T}_\text{i} + \beta_2 \, \text{CO}_{2_j} + \beta_3 \left( \Delta \text{T}_\text{i} \times \text{CO}_{2_j} \right) + \beta_4 \, \text{Collection}_\text{c} + \\
\beta_5 (\Delta \text{T}_\text{i} \times \text{Collection}_\text{c}) + \beta_6 \left( \text{CO}_{2_j} \times \text{Collection}_\text{c} \right) + \beta_7 \left( \Delta \text{T}_\text{i} \times \text{CO}_{2_j} \times \text{Collection}_\text{c} \right) + \varepsilon_{\text{cij}}
\end{aligned}
$$

Here, ${k_{deacc}}_{\text{cij}}$ is the deacclimation rate for amount of warming $i$, and $CO_2$ level $j$ at the time of Collection $c$. $\beta_0$ is the overall intercept, while $\beta_1$, $\beta_2$ and $\beta_3$ are the fixed effects of warming treatment, $CO_2$, and their interaction, respectively. $\beta_4$ represents differences in baseline in deacclimation rate among collections; $\beta_5$, $\beta_6$, and $\beta_7$ represent collection-specific differences in warming treatment and $CO_2$; and $\varepsilon_{\text{ijk}}$ is the residual error term. $\text{M1}_{\text{deacc}}$ was simplified into $\text{M2}_{\text{deacc}}$ by removing $CO_2$ interactions ($\text{M2}_{\text{deacc}}$: $\Delta T$ + Collection + $\Delta T$ × Collection + $CO_2$) and then into $\text{M3}_{\text{deacc}}$ by removing $CO_2$ altogether ($\text{M3}_{\text{deacc}}$: $\Delta T$ + Collection + $\Delta T$ × Collection). All models were evaluated based on *p*-values for individual parameter estimates and based on AIC. $CO_2$ had no significant main effect or interaction in any species, and removing $CO_2$ terms did not reduce model performance (**Table S3.1**), therefore $CO_2$ was excluded from all further analyses of deacclimation rates and data were combined for the two plots.

**Table S3.1. Summary of linear model results for deacclimation rate responses to different environmental variables across four species.** Linear models of deacclimation rate as function of temperature treatment ($\Delta T$), $CO_2$, and collection. Values shown for each variable are *p*-values from ANOVA tests. Absent *p*-values indicate variable is not included in the model. Adjusted $R^2$ represents the proportion of variance explained by fixed effects. AICc is the Akaike Information Criterion corrected for small sample size.

| Species | Model | Environmental variables | | | | | | | Adj. $r^2$ | AICc |
|---|---|---|---|---|---|---|---|---|---|---|
| | | $\Delta T$ | $CO_2$ | Collection | $\Delta T \times CO_2$ | $\Delta T$ × Collection | $CO_2$ × Collection | $\Delta T \times CO_2$ × Collection | | |
| *L. laricina* | $M1_{deacc}$ | 0.05 | 0.16 | <0.001 | 0.89 | 0.61 | 0.80 | 0.77 | 0.80 | 114.22 |
| | $M2_{deacc}$ | 0.04 | 0.14 | <0.001 | | 0.51 | | | 0.82 | 88.25 |
| | $M3_{deacc}$ | 0.04 | | <0.001 | | 0.52 | | | 0.82 | 88.95 |
| *P. mariana* | $M1_{deacc}$ | 0.02 | 0.41 | <0.001 | 0.88 | 0.53 | 0.07 | 0.97 | 0.46 | –6.79 |
| | $M2_{deacc}$ | 0.02 | 0.41 | <0.001 | | 0.53 | | | 0.46 | –25.60 |
| | $M3_{deacc}$ | 0.02 | | <0.001 | | 0.52 | | | 0.46 | –26.74 |
| *C. calyculata* | $M1_{deacc}$ | 0.58 | 0.19 | <0.001 | 0.61 | 0.77 | 0.29 | 0.09 | 0.85 | 93.61 |
| | $M2_{deacc}$ | 0.61 | 0.21 | <0.001 | | 0.84 | | | 0.84 | 94.56 |
| | $M3_{deacc}$ | 0.60 | | <0.001 | | 0.84 | | | 0.83 | 94.52 |
| *R. groenlandicum* | $M1_{deacc}$ | 0.56 | 0.55 | <0.001 | 0.36 | 0.22 | 0.85 | 0.97 | 0.69 | 110.47 |
| | $M2_{deacc}$ | 0.52 | 0.53 | <0.001 | | 0.14 | | | 0.73 | 75.09 |
| | $M3_{deacc}$ | 0.53 | | <0.001 | | 0.14 | | | 0.73 | 73.59 |

Collections retained: *L. laricina* n = 13; *P. mariana* n = 18, *C. calyculata* n = 12; *R. groenlandicum* n = 16.

### Note S4. Warming reshapes chilling accumulation differently in the understory and overstory

Seasonal patterns in budbreak timing and thermal sensitivity are driven by the temperatures each plant experiences. To characterize how warming altered chill accumulation, we calculated seasonal chill with the Dynamic Model for all treatments at the two canopy positions: the understory record (0.5 m, replaced by 0 m when snow was present), relevant to *C. calyculata* and *R. groenlandicum*, and 2 m height, relevant to the overstory species *L. laricina* and *P. mariana* (**Fig. S4.1**). The temperature at 0m was used when snow was present to better represent the temperatures experienced by plants that were bent and covered by snow, rather than the static temperature at 0.5m.

For the understory (~0.5 m), warming had a positive effect on chilling accumulation: all warming treatments accumulated slightly more chill portions than the ambient reference by season’s end, with treatment curves running nearly parallel throughout the season (**Fig. S4.1**). At 2 m, warming reduced total chilling accumulation in a treatment-dependent, nonlinear way. Treatment curves followed a parallel trajectory until mid-winter, after which the unheated control plateaued while warming treatments kept accumulating chill. Warming also caused chilling curves to plateau earlier in the spring: the +9.00 °C treatment reached 95% of its seasonal maximum by late March, roughly five to six weeks earlier than the unheated control, which did not plateau until early May.

Warming affected total seasonal chill in opposite directions at the two positions (warming × canopy position interaction in a mixed model). Across seasons, total chill decreased with warming at 2 m (-1.3 portions $°C^{-1}$, $p = 0.046$) and tended to increase with warming in the understory (+1.5 portions $°C^{-1}$, $p = 0.069$).

For much of the coldest period, understory shrubs are insulated beneath snowpack, which buffers plants from temperature fluctuations and maintains warmer subzero temperatures (Charrier et al., 2026). Therefore, understory shrubs and overstory trees experience fundamentally different chill accumulation environments, even within the same warming treatment. Due to these differences, dormancy responses of individual species cannot be interpreted independently of the vertical thermal structure of the stand, where canopy dimensions and spatial heterogeneity determine the decoupling of microclimates from ambient air temperature (Charra-Vaskou et al., 2026; Charrier et al., 2026; Snyder & Spano, 2024). Despite the differences in thermal environments, and thus patterns of chilling accumulation, deacclimation potential progression in response to chilling was similar across these two functional types. This shows that thermal-time metrics work well when accurate temperatures experienced by the plants are used.

Warming contributed to the heterogeneity in temperatures experienced by increasing snowmelt, where warmed plots had both the warmest and coldest temperatures at the understory level. This can increase the probability of bud dieback (Charra-Vaskou et al., 2026; Semenchuk et al., 2013; Wagner et al., 2021), which we observed in the form of midwinter damage in warmer plots (Campos-Arguedas et al., 2026). Here, we also observed this as a decrease in budbreak percentage in understory species within warmer treatments (**Fig. S1.1**). While percent budbreak can be used as a metric for dormancy evaluation [as in Wu et al. (2026)], bud mortality caused by the temperature manipulation limited its usefulness here. Together, these microclimatic and snow-mediated effects imply that community-level forecasts built on canopy-air temperature alone are likely to misrepresent understory dormancy progression.

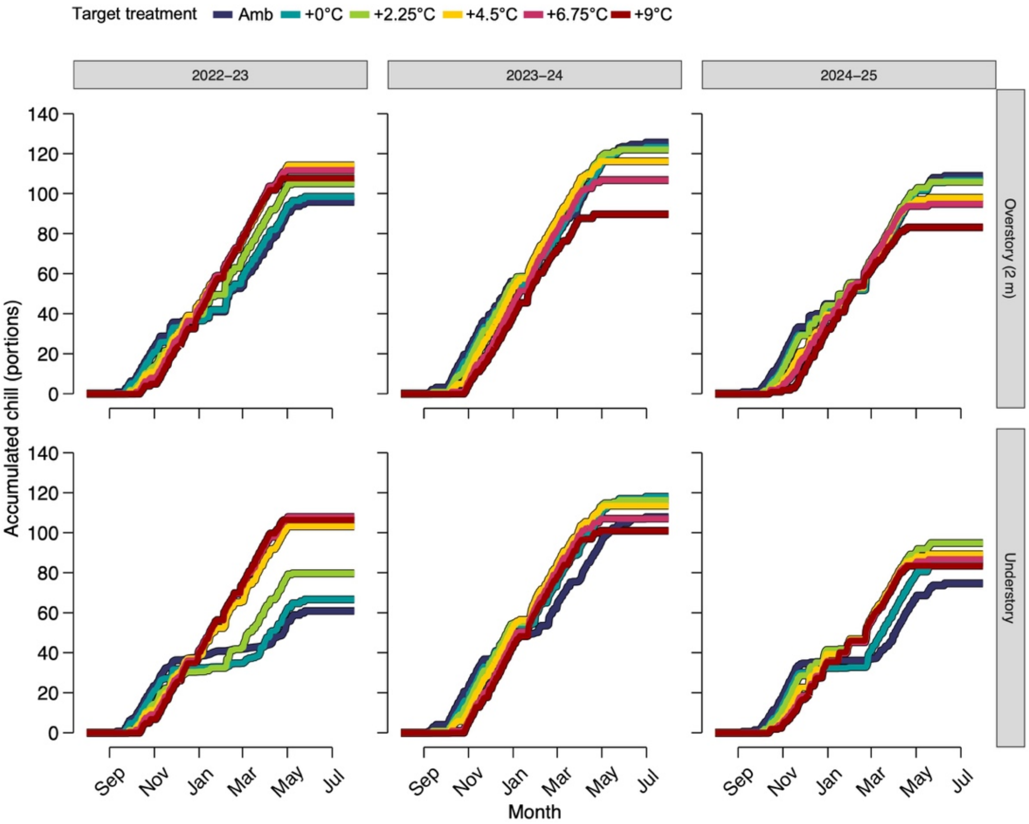


**Figure S4.1. Chilling accumulation for all three seasons** at both canopy positions.
